# Discovery of a biosynthetic pathway for metabolic disease-associated delta-valerobetaine by anaerobic human gut bacteria

**DOI:** 10.64898/2026.12.18.775298

**Authors:** Samuel C. Syberg, Timothy J. Hall, Joe J. Lim, Nolan Clayton, Sean M. Gibbons, Lauren J. Rajakovich

**Affiliations:** Department of Chemistry, University of Washington, Seattle, WA; Institute for Systems Biology, Seattle, WA; Department of Environmental and Occupational Health Sciences, University of Washington, Seattle, WA; Department of Biomedical Engineering, Tandon School of Engineering, New York University, New York, NY; Department of Bioengineering, University of Washington, Seattle, WA; Department of Genome Sciences, University of Washington, Seattle, WA

**Author notes:** **Correspondence:** Lauren Rajakovich.

**Keywords:** gut microbiota, metabolism, delta-valerobetaine, *N,N,N*-trimethyl-5-aminovaleric acid, 5-aminovaleric acid betaine, *N,N,N*-trimethyllysine, metabolic disease, Lachnospiraceae, Blautia, Lactonifactor

## Abstract

Delta-valerobetaine (dVB) is a gut microbial metabolite that impairs host fatty acid oxidation and is associated with human metabolic diseases, such as type II diabetes. Despite its health relevance, the specific bacteria and metabolic pathway responsible for dVB biosynthesis in the human gut are not well established. Here, we discover that select members of the *Lachnospiraceae* family use an oxidative Stickland-like metabolic pathway for dVB biosynthesis from the non-canonical amino acid trimethyllysine (TML). We identify the gene cluster responsible for TML metabolism, which is encoded non-uniformly in *Lactonifactor* and *Blautia* species. We show that monocolonization of gnotobiotic mice with *Blautia producta* leads to elevated systemic levels of dVB. Human multi-omic analyses establish positive correlations between the identified genes and organisms with higher dVB levels linked to metabolic disease. These results reveal a previously overlooked group of human gut bacteria as important producers of a disease-associated metabolite.

## INTRODUCTION

Metabolites produced by the human gut microbiota are important modulators of host biology and health.^1–5^ Many metabolites are produced exclusively through microbial synthesis,^6,7^ introducing a new pool of bioactive molecules into the gastrointestinal tract and systemic host circulation.^8–13^ These molecules can act as ligands, substrates, and inhibitors of host proteins, influencing various biological processes that ultimately contribute to human health or disease.^1,2^ Importantly, the production of these bioactive metabolites is highly variable between individuals due to differences in microbiome composition.^9,13^ However, in many cases, the specific microbes and pathways leading to bioactive metabolite production in the gut microbiota remain unknown. This gap in knowledge hinders our ability to accurately predict metabolic functions from microbiome composition and evaluate links to human disease.

Delta-valerobetaine (dVB), also known as *N,N,N*-trimethylaminovaleric acid (TMAVA) or 5-aminovaleric acid betaine (5-AVAB), is a gut microbial metabolite implicated in human health.^14^ High levels of dVB in blood circulation are correlated with several metabolic disorders, including metabolic dysfunction-associated steatohepatitis and steatotic liver disease (MASH/MASLD),^15,16^ obesity,^15–17^ diabetes,^18–20^ and cardiometabolic disease.^17,21^ Elevated dVB levels are also positively correlated with age, an intriguing link given that dVB has been shown to promote cognitive decline in mice.^22^ In contrast, a recent study reported an inverse correlation with age and suggested potential protective effects of dVB in aging.^23^ dVB has also been reported to improve gut barrier function,^24^ and have beneficial antioxidant,^25^ anti-inflammatory,^25^ and anticancer properties,^26,27^ albeit at high non-physiological concentrations. Together, these reports suggest an important, but complex role for dVB in health and disease.

Mechanistic studies indicate that dVB directly impacts host biology by interfering with fatty acid metabolism. Administration of dVB to mice impairs mitochondrial fatty acid β-oxidation, alters carnitine and acylcarnitine metabolites, and induces various phenotypes of metabolic syndrome, including weight gain, increased adipose tissue fat, and lipid and triglyceride accumulation in the liver, heart, plasma, and serum.^15–17^ These effects of dVB treatment mimic phenotypes of BBOX1^-/-^ mice, which lack an essential enzyme in L-carnitine biosynthesis, and can be rescued with supplemental carnitine.^17^ In agreement with these physiological effects, biochemical studies have established that dVB is both a substrate and inhibitor of host proteins involved in L-carnitine synthesis and transport.^17,28–31^ *In vitro* studies have shown that BBOX1 converts dVB to an L-carnitine analog, referred to as homocarnitine.^28,30^ This carnitine derivative also acts as an inhibitor of the carnitine transporter OCTN2^29,31^ and can be further acylated by host acyltransferases to generate fatty acyl-homocarnitines.^30^ Homocarnitine and acyl-homocarnitines have been detected in mice administered dVB, as well as human serum and urine,^30^ providing evidence of this metabolism *in vivo*. Thus, both microbially produced dVB and host-modified dVB derivatives may play roles in disrupting host lipid metabolism and contributing to metabolic syndrome.

dVB originates from the gut microbiota and the diet. The levels of dVB in germ-free and antibiotic-treated mice are low to undetectable.^15,16,22,32–35^ In humans, circulating levels of dVB are disrupted following bowel purge and microbiome recovery.^15^ Although gut microbes have a clear role in dVB production, human metabolome analyses have shown that diet is the primary factor determining serum dVB variance.^10,20^ Some food sources, such as ruminant meat and milk, contain dVB itself.^36^ However, diet is also a major source of *N_ε_,N_ε_,N_ε_*-trimethyl-L-lysine (TML), which has been identified as a precursor for gut microbial production of dVB through isotope-tracer studies in conventional mice and *ex vivo* mouse stool incubations.^15,17^ This non-canonical amino acid is most abundant in plant-based foods, vegetables, and whole grains,^37^ but is also found in animal products.^38^ Indeed, humans and mice fed a whole grain diet, which contains TML but lacks detectable dVB, had elevated dVB levels in serum.^39^ Together, these studies support a model where gut microbial metabolism of dietary TML is a predominant mechanism of dVB production.

While previous work supports a key role of microbial metabolism in dVB production, there is a critical gap in knowledge of the specific bacteria and biochemical pathways responsible for this metabolic function in the anoxic gut. A few gut commensals and human pathogens have been reported to produce dVB in limited quantities, including *Escherichia coli, Bifidobacterium longum, Bifidobacterium pseudocatenulatum, Salmonella typhimurium, Enterococcus faecalis,* and *Pseudomonas aeruginosa*.^15–17,23^ In addition, a pair of enzymes, an amino acid monooxygenase (DavB) and an amidase (DavA), have been implicated in the biosynthesis of dVB.^16,17^ These enzymes natively metabolize lysine to 5-aminovalerate (5-AVA), the non-methylated analog of dVB, in the soil bacterium *Pseudomonas putida*.^40^ However, DavAB homologs from commensal gut microbes have not been characterized. Additionally, this biochemical pathway requires molecular oxygen, raising questions about its relevance in the anoxic environment of the human gut.

In this work, we discovered a distinct metabolic pathway for dVB biosynthesis in commensal, anaerobic human gut bacteria. We elucidated the biochemical steps for conversion of TML to dVB under anaerobic conditions and identified the genes and enzymes required for this metabolism. Using this knowledge, we determined that this metabolic function is exclusive to host-associated Clostridia in the *Lachnospiraceae* family but is restricted to select genera, species, and strains within this family. In addition, we demonstrated that monocolonization of germ-free mice with a dVB-producing strain elevates host dVB levels. We found that the genes required for dVB biosynthesis are associated with dVB in human stool, yet a select dVB-producing strain is associated with human serum dVB. Furthermore, we found that the strength of the association between this strain and dVB in humans is dependent on sex and metabolic health. This knowledge sets the stage to improve our understanding of these anaerobic bacteria and dVB biosynthesis in human health and disease.

## RESULTS

### Members of the *Lachnospiraceae* family metabolize TML to dVB in anaerobic conditions

To test the hypothesis that dVB is microbially produced in the absence of oxygen, we cultured microbial consortia from human fecal samples under strict anaerobic conditions for 72 h in rich media supplemented with TML and monitored dVB production using targeted LC-MS/MS. In this initial screen, dVB was produced in cultures derived from five out of 12 donors (**Figure 1A, S1A**). To confirm these results, glycerol stocks of these five positive cultures were used to inoculate biological replicates in fresh media containing TML, showing repeatable dVB production but with notable variation in the final levels between donors and replicate samples (**Figure 1A** *inset*). We attribute the variability across biological replicates to stochastic community assembly arising from each independent culture inoculum. Overall, this screen of healthy fecal samples establishes that human gut bacteria produce dVB in the absence of oxygen and that these dVB-producing organisms are prevalent members of the commensal gut microbiota.

**Figure 1.**
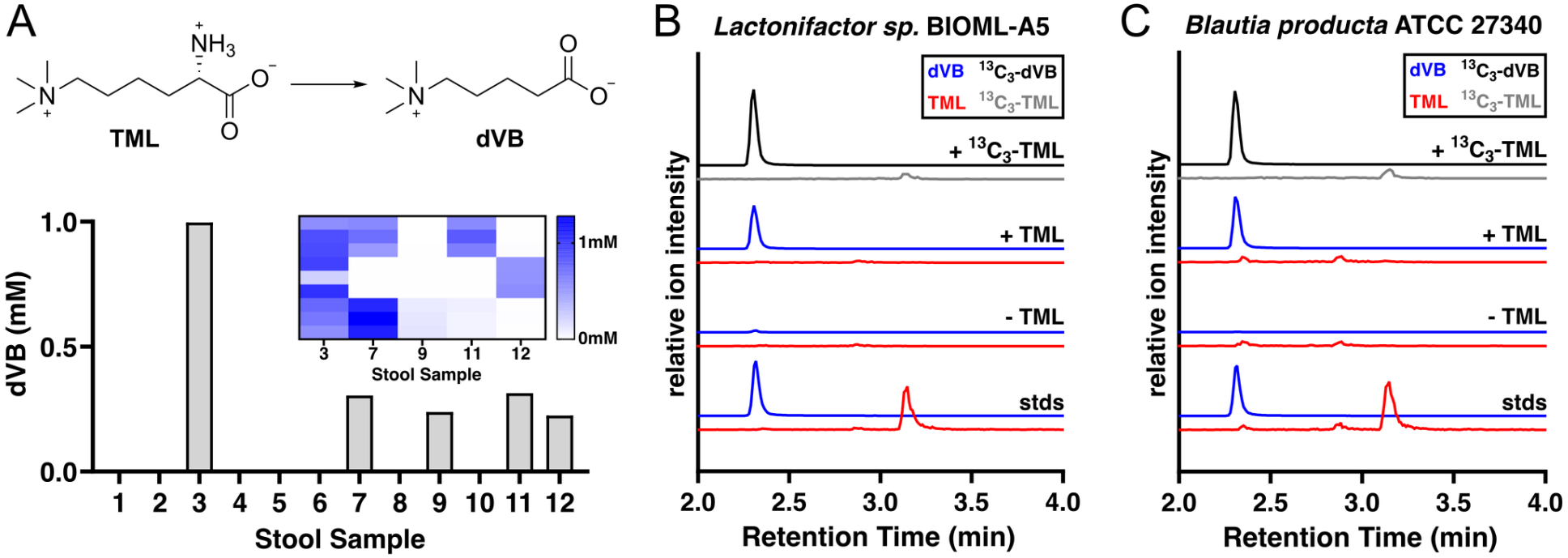
Anaerobic metabolism of TML to dVB in human gut bacterial communities and isolates. **(A)** Concentrations of dVB in cultures inoculated with human fecal samples after 72 h of anaerobic growth in the presence of 1 mM TML. *Inset:* Biological replicates of bacterial consortia derived from 5 dVB-producing stool samples cultured anaerobically for 72 h with 1 mM TML. **(B-C)** LC-MS/MS chromatograms of dVB (160.1→54.9 *m/z* or 163.1→57.9 *m/z* for ^13^C_3_-dVB) and TML (189.05→83.9 *m/z* or 192.05→86.9 *m/z* for ^13^C_3_-TML) from cultures of **(B)** *Lactonifactor sp.* BIOML-A5 or **(C)** *Blautia producta* ATCC 27340 supplemented with 1 mM TML, ^13^C_3_-TML, or without supplementation after 24 h. Chromatograms are representative of three independent replicates.

To identify specific gut microbes that produce dVB, we screened a panel of 97 gut bacterial isolates (**Table S1**) for anaerobic conversion of TML to dVB. This taxonomically diverse panel included several commensal and pathogenic gut bacteria that were previously reported to produce dVB.^15–17^ However, we did not observe dVB production from these strains when assessing TML metabolism in anaerobic culture conditions (**Figure S1B**), except for minimal production by *P. aeruginosa* PAO1 (see additional discussion in **Supplemental Information Note**). These results are consistent with the requirement for dioxygen in the DavAB pathway. Instead, a previously unreported bacterial isolate in this screen, *Lactonifactor sp.* BIOML-A5, was found to accumulate dVB in anaerobic conditions when supplemented with TML (**Figure 1B**). We observed that the rate of dVB production was similar to the rate of TML consumption (**Figure S1C-D**), suggesting that TML is the biosynthetic precursor. To confirm that dVB originates from TML, we supplemented cultures with [^13^C]_3_-isotopically labeled TML and observed the expected higher *m/z* (+3) for the precursor and product ions corresponding to dVB (**Figure 1B**). We also tested L-lysine and 5-AVA as alternative precursors or intermediates; however, supplementation of *Lactonifactor* cultures with these molecules did not lead to dVB production compared to controls (**Figure S1E**). Together, these results support the conclusion that dVB originates from TML metabolism in the obligate anaerobe *Lactonifactor sp.* BIOML-A5.

To identify additional dVB-producing organisms, we also attempted to isolate bacterial strains from a human fecal sample that converted TML to dVB in our original screen. We performed successive rounds of passaging in different media and screened individual colonies to acquire an isolate that accumulated dVB in cultures supplemented with TML. Based on 16S rRNA gene sequencing, this isolate was classified as a strain of *Blautia producta* (99.48% nucleotide identity) or *Blautia coccoides* (99.58% nucleotide identity), leading us to test the type strain *Blautia producta* ATCC 27340 for the ability to convert TML to dVB. Indeed, the *B. producta* type strain produced stoichiometric amounts of dVB when supplemented with TML in anaerobic cultures (**Figures 1C, S1F**) and was used for all subsequent experiments. Like *Lactonifactor*, *B. producta* is also an obligate anaerobe belonging to the *Lachnospiraceae* family of Clostridia, suggesting that members of this taxonomic group may be overlooked contributors to dVB production in the human gut microbiota.

### TML metabolism to dVB involves a three-step, oxidative Stickland-like pathway

To determine the metabolic pathway for dVB biosynthesis in these organisms, we first searched the *Lactonifactor sp.* BIOML-A5 and *B. producta* genomes for homologs of the *P. putida* DavAB proteins previously reported in the literature. However, no hits were detected for DavA (UniProt ID: Q88QV2) with >30% amino acid sequence identity or for DavB (UniProt ID: Q88QV1) with an e-value cutoff of <10^-5^. The absence of these genes, in addition to the fact that dVB production is O_2_-independent, prompted us to consider alternative pathways for dVB biosynthesis in these anaerobic bacteria. We hypothesized that TML could be converted to dVB through two distinct pathways, which were inspired by known types of bacterial amino acid metabolism (**Figure 2A**). Pathway A is based on the oxidative branch of Stickland metabolism, a specific type of amino acid fermentation used by some Clostridia.^41,41–46^ Pathway B is similar to lysine metabolism in *E. coli* that produces 5-AVA,^47^ the non-methylated analog of dVB. We rationalized that determining the biosynthetic pathway to dVB would aid in the identification of the genes and enzymes involved in this metabolism.

**Figure 2.**
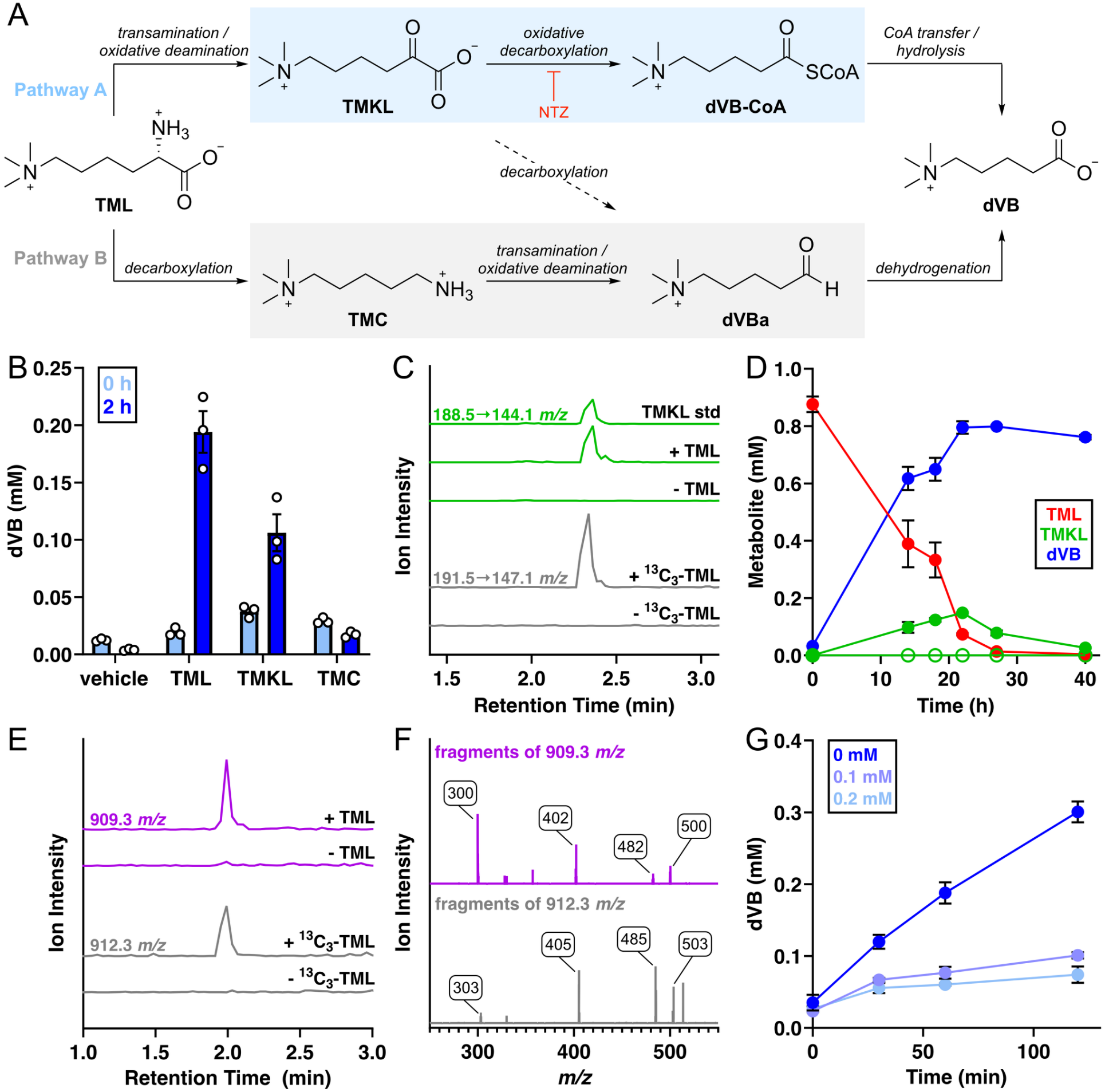
Oxidative Stickland-like TML metabolism in *Lactonifactor sp.* BIOML-A5. **(A)** Hypothesized pathways for TML metabolism to dVB. **(B)** Concentrations of dVB in resting cell suspensions incubated with 1 mM TML, TMKL, TMC, or water (vehicle) for 2 h. **(C)** LC-MS/MS chromatograms of TMKL (188.5→144.1 *m/z*) and ^13^C_3_-TMKL (191.5→147.1 *m/*z) from resting cell suspensions incubated with 1 mM TML, ^13^C_3_-TML, or water (vehicle) for 2 h. **(D)** Metabolite concentrations over time from cell cultures supplemented with TML (filled circles) or vehicle (open circles). **(E)** Extracted ion chromatograms for dVB-CoA (909.3 *m/z*) and ^13^C_3_-dVB-CoA (912.3 *m/z*) in resting cell suspensions incubated for 1 h with 1 mM TML, ^13^C_3_-TML, or water (vehicle). **(F)** Mass spectra of product ions from fragmentation of the dVB-CoA parent ion. **(G)** Concentrations of dVB in resting cell suspensions incubated with varying concentrations of NTZ. Chromatograms shown are representative of three independent replicates.

To investigate these proposed biosynthetic routes, we tested whether key intermediates from each pathway could be converted to dVB in resting cell suspensions of *Lactonifactor sp.* BIOML-A5. When cells were incubated with the proposed intermediate for Pathway A, *N_ε_,N_ε_,N_ε_*-trimethyl-α-ketolysine (TMKL), dVB accumulation was observed; however, dVB was not produced with the putative intermediate for Pathway B, *N_δ_,N_δ_,N_δ_-*trimethylcadaverine (TMC) (**Figure 2B**). To test whether cellular uptake of TMC was preventing dVB production, TMC was incubated with cell lysates of *Lactonifactor sp.* BIOML-A5, but similarly, dVB production was not observed (**Figure S2A**). Next, we looked for accumulation of TMKL in cell suspensions of *Lactonifactor sp.* BIOML-A5 and *B. producta* incubated with the TML precursor. Analysis of the cell extracts by LC-MS/MS showed accumulation of a metabolite with the same retention time, precursor ion *m/z*, and fragmentation pattern as the TMKL standard (**Figure 2C, S2B**). Additionally, the expected mass increase for this metabolite was observed when cells were incubated with the [^13^C]_3_-TML isotopolog (**Figure 2C, S2B**), confirming that it is derived from TML. Lastly, we detected time-dependent accumulation and decay of TMKL in *Lactonifactor* cultures supplemented with TML and complete absence of TMKL in cultures without TML (**Figure 2D**). Collectively, these results are consistent with TMKL as a key intermediate in dVB biosynthesis, supporting Pathway A for TML metabolism by human gut bacteria.

To provide additional support for Pathway A, we also analyzed cellular metabolite extracts for the second proposed intermediate, delta-valerobetainyl-CoA (dVB-CoA). When resting cell suspensions of *Lactonifactor sp.* BIOML-A5 or *B. producta* were incubated with TML, a new metabolite was detected with a precursor ion (909.3 *m/z*) and fragmentation pattern consistent with dVB-CoA, which was absent in controls without TML (**Figures 2E-F, S2C-E**). When using the [^13^C]_3_-TML isotopolog, we observed the expected mass shift of +3 *m/z* for the precursor ion and product ions detected by tandem MS/MS, supporting the assignment of this metabolite (**Figure 2E-F, S2C-E**). The detection of a dVB thioester intermediate further supports Pathway A and also indicates an oxidative mechanism, rather than non-oxidative, for TMKL decarboxylation (**Figure 2A**).

To further distinguish between possible decarboxylation pathways, we tested the effect of the small molecule nitazoxanide (NTZ) on dVB production. This chemical inhibitor acts on enzymes in the oxoacid:ferredoxin oxidoreductase (OFOR) family, which catalyze oxidative decarboxylation of α-keto acids.^48,49^ TML conversion to dVB was monitored by LC-MS/MS in resting cell suspensions of *Lactonifactor sp.* BIOML-A5 and *B. producta* incubated with varying concentrations of NTZ. We observed a dose-dependent reduction in the rate of dVB production in both organisms (**Figures 2G, S2F**), indicating that the two bacteria share a common mechanism for dVB production. Additionally, the sensitivity of dVB biosynthesis to NTZ inhibition further implicates an OFOR-like enzyme and oxidative decarboxylation in TML metabolism.

### Comparative genomics and transcriptomics reveal the dVB biosynthesis gene cluster

Using our biochemical knowledge of TML metabolism to dVB, we took a genome mining approach to identify candidate gene clusters encoding the enzymes responsible for this pathway. First, based on the requirement for an OFOR, we searched the *Lactonifactor sp.* BIOML-A5 genome for proteins with a thiamine pyrophosphate (TPP) binding domain, a necessary cofactor for OFOR activity. Next, we analyzed the genomic context of the identified OFOR candidates for neighboring genes that encode the other two essential enzymes in Pathway A (**Figure 2A**): a dehydrogenase or aminotransferase for the first step and a CoA transferase or thioesterase for the third step. Based on these criteria, we identified nine candidate gene clusters in the *Lactonifactor sp.* BIOML-A5 genome. We then searched for homologous gene clusters encoded in the second identified producer, *B. producta*, and absent in the genomes of *Clostridia* that do not produce dVB (**Table S1**). We identified a top candidate gene cluster present in both dVB-producing organisms that consisted of six genes with high sequence identity, which we designate as *dvbABCDEF* (**Figure 3A, Table S2**). This minimum gene cluster includes a transcriptional regulator, a transporter, a dehydrogenase, four OFOR subunits (αβγδ), and a CoA ligase.

**Figure 3.**
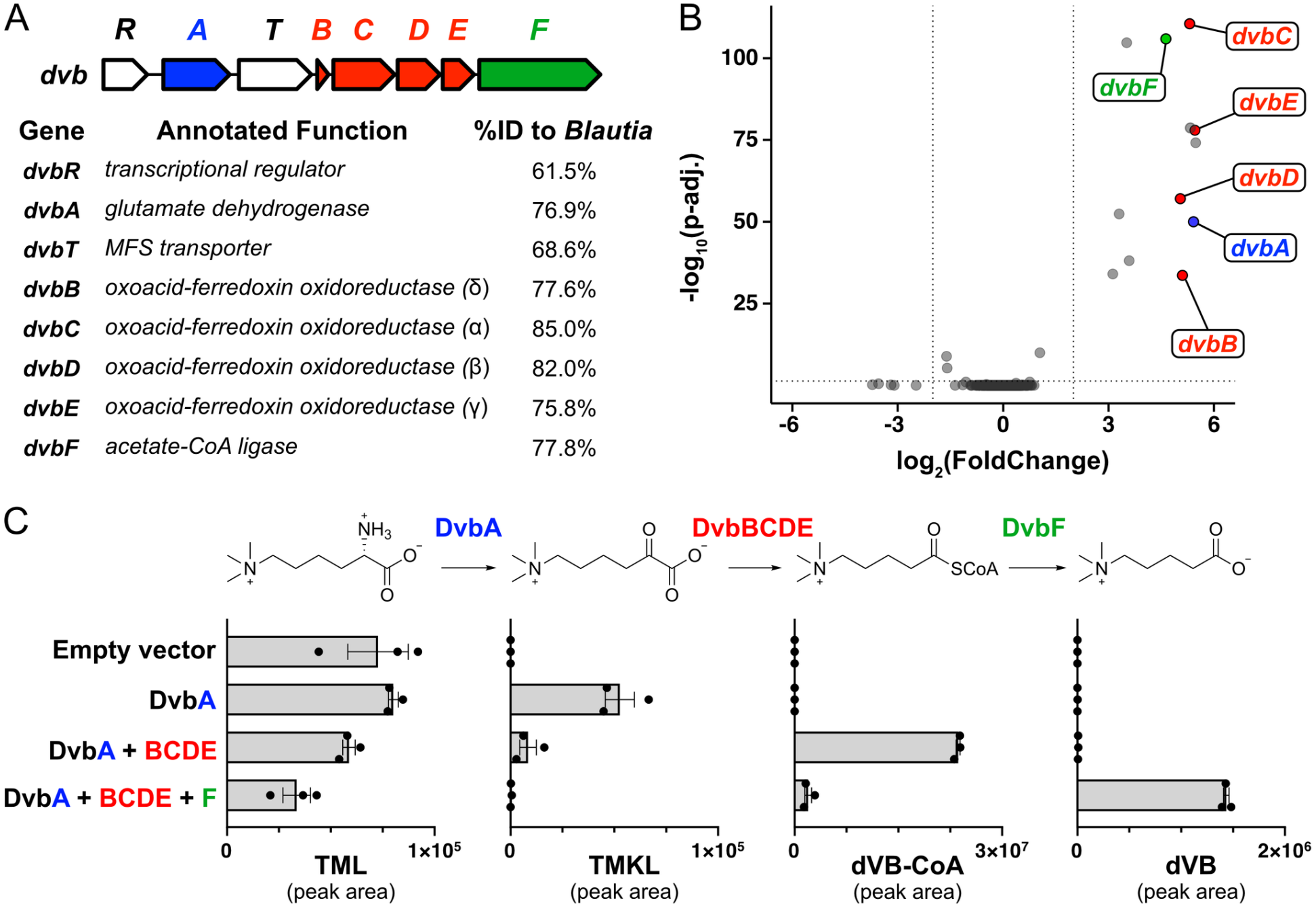
The *dvb* genes in *Lactonifactor sp.* BIOML-A5 are upregulated by TML and encode enzymes for dVB biosynthesis. **(A)** Minimum gene cluster for dVB biosynthesis. **(B)** Differential gene expression analysis of cell cultures supplemented with TML compared to vehicle control (water). Dotted lines indicate *p_adj_* = 0.05 and |log_2_(FC)| = 2 cutoffs. **(C)** Scheme depicting the biochemical reaction performed by each enzyme in the *dvb* gene cluster. Metabolites detected by LC-MS/MS from incubations of 1 mM TML with *E. coli* lysates expressing the *dvb* enzymes for 2 h.

We also conducted an untargeted transcriptomic analysis to identify genes upregulated by the presence of TML. In resting cell suspension assays, we observed robust dVB production when cells were cultured in the presence of TML, but minimal conversion of TML to dVB when cells were cultured without TML or with structurally similar molecules (**Figure S3A-B**). Based on these results, we inferred that TML induces the expression of genes responsible for dVB production, enabling their identification through differential expression analysis. By comparing transcripts of *Lactonifactor sp.* BIOML-A5 cultured in the presence and absence of TML, we found that the gene candidates *dvbABCDEF* were significantly upregulated (∼30-fold) by TML (**Figure 3B**, **Table S3**). Conversely, these genes were not upregulated by DL-carnitine, a structurally similar quaternary ammonium compound that does not induce dVB production (**Figure S3C, Table S3**). We also noted that five additional genes (*dvbGHIJK)* encoded upstream and downstream of the *dvbABCDEF* genes in the *Lactonifactor sp.* BIOML-A5 genome were significantly upregulated (>8-fold) by the presence of TML (**Figure S3D, Table S3**). Overall, this untargeted analysis supports the *dvb* gene cluster identified by genome mining as the primary candidate for TML metabolism to dVB.

We then tested the proposed functions of the three enzymes encoded in the *dvb* gene cluster from *Lactonifactor sp.* BIOML-A5 through heterologous expression in *E. coli.* Each protein (DvbA, DvbBCDE, and DvbF) was overexpressed in a separate *E. coli* culture, and then the lysates from each culture were combined and incubated with TML. We observed significant dVB production in the combined *E. coli* lysate compared to a control expressing an empty vector (**Figure 3C**). In addition, we detected accumulation of the expected pathway intermediates, TMKL and dVB-CoA, when analyzing the dehydrogenase DvbA lysate alone or in combination with the oxidoreductase DvbBCDE, respectively (**Figure 3C**). These results demonstrate that the three candidate enzymes perform the hypothesized biochemical functions and are sufficient to convert TML to dVB *in vitro*.

### Select *Lachnospiraceae* bacteria encode the gene cluster for dVB biosynthesis

With the genetic biomarkers of dVB biosynthesis identified, we then profiled the distribution of this metabolism in sequenced bacterial genomes. We performed BLAST searches for each of the enzymes in the pathway (DvbA, DvbC, DvbF) and constructed phylogenetic trees using hits only from organisms that encode homologs of all three enzymes (**Figures S4-6**, **Table S4**). For each protein phylogeny, the *Lactonifactor* query was located within a distinct clade of sequences almost entirely from *Blautia* and *Lactonifactor* species. These proteins have high sequence identity (>76%) to the biochemically validated *Lactonifactor* enzymes. In contrast, the nearest neighbor clades in each tree have significantly lower sequence identity and also include *Lactonifactor* proteins that were not upregulated in response to TML. For these reasons, we concluded that only the homologs in the same clade as the *Lactonifactor* proteins are functional orthologs capable of dVB biosynthesis. In total, we identified 48 unique strains that encode the *dvb* gene cluster, which all belong to the *Lachnospiraceae* family (12 *Lactonifactor*, 35 *Blautia*, and 1 *Hominiventricola*) (**Table S5**).

To further understand the distribution of dVB biosynthesis in human-associated *Lachnospiraceae* bacteria, we mapped the presence of the *dvb* gene cluster onto a 16S rRNA phylogenetic tree of this family (**Figures 4 and S7, Table S6**). As previously noted, only organisms belonging to the genera *Lactonifactor* and *Blautia* encode for *dvb* homologs. However, this phylogenetic tree revealed significant strain and species variation within the *Blautia* genus. While the gene cluster is present in all isolated strains of *Lactonifactor*, it is found in only 6 out of 24 *Blautia* species and is not uniformly present within these species. For example, only a few strains of *B. massiliensis* encode the gene cluster, but the majority do not. To test whether the presence of the *dvb* gene cluster is predictive of TML metabolism, we evaluated selected strains for the ability to produce dVB in cell cultures with different rich media. As predicted, only strains that encode *dvb* homologs produced detectable levels of dVB in the tested growth conditions (**Figures 4 and S8, Table S6**). Interestingly, the amount of dVB produced varied depending on the strain and the media (**Figure S8**), suggesting possible differences in enzyme activity or transcriptional regulation. This narrow and non-uniform distribution of the *dvb* gene cluster in bacterial genomes suggests that only specific *Lachnospiraceae* contribute to dVB production in the human gut microbiota.

**Figure 4.**
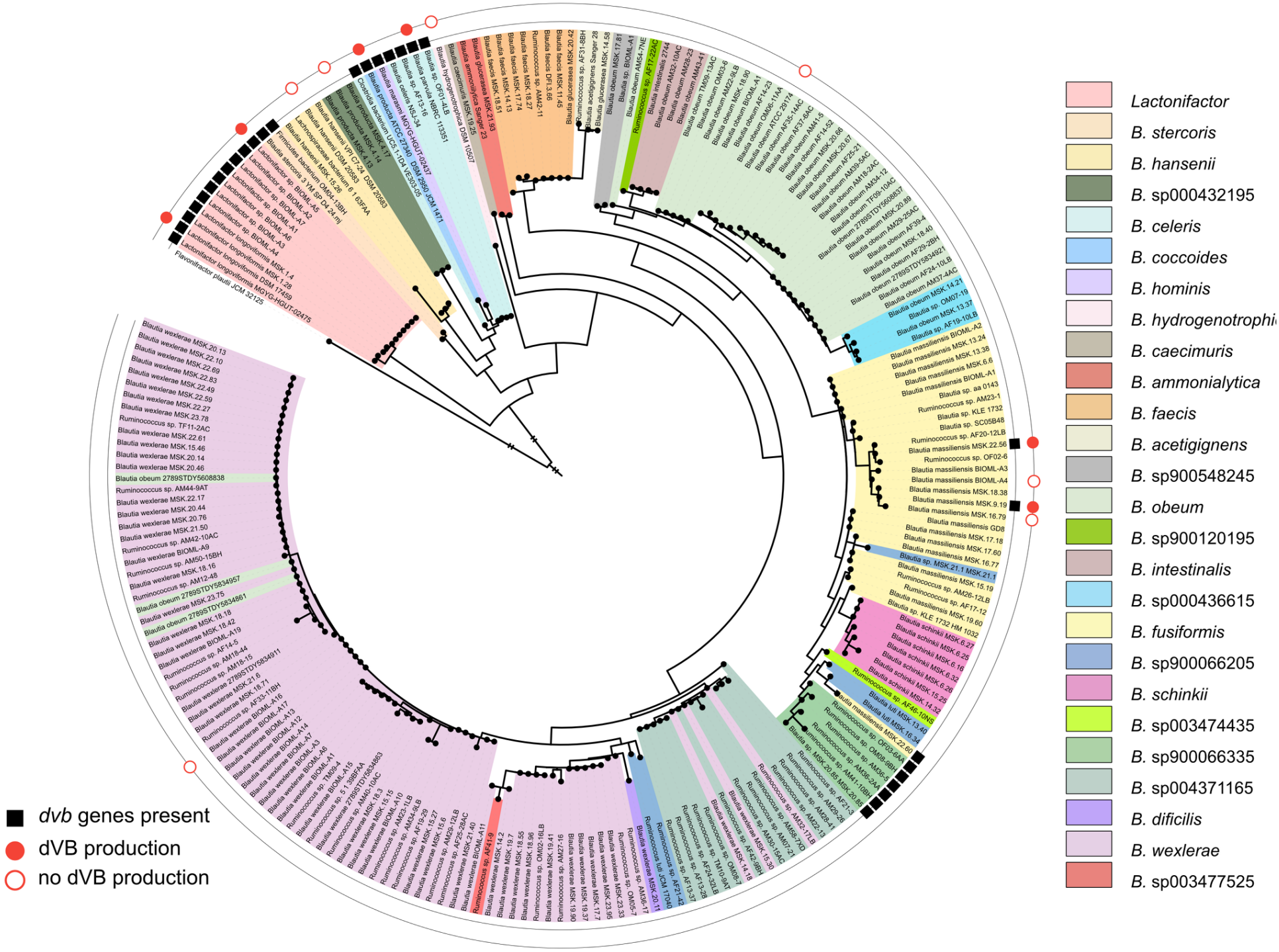
Distribution of the *dvb* gene cluster and dVB biosynthesis in *Blautia* and *Lactonifactor*. A phylogenetic tree was constructed using the 16S rRNA gene sequences for all human-associated *Lachnospiraceae* bacteria (**Figure S7, Table S6**). Only the clades containing *Blautia* and *Lactonifactor* species are depicted in this representation. Strain names and colors are based on IMG taxonomy and GTDB taxonomy, respectively (**Table S6**). Strains encoding the gene cluster are denoted with a black square. Strains tested for dVB biosynthesis *in vivo* are marked with a red circle. Filled circles indicate confirmed dVB production and empty circles indicate no observed dVB production.

### *B. producta* increases systemic levels of dVB in mice

Next, we evaluated the ability of the human gut bacterium *B. producta* to produce dVB from TML in an animal model. As outlined in **Figure 5A**, *B. producta* was introduced to germ-free mice via oral gavage and monocolonization was confirmed on days 3 and 7 by 16S rRNA sequencing of fecal pellets. After day 7, the drinking water was supplemented with 1 mM TML for 3 days before sacrifice and sample harvesting for targeted metabolite analysis by LC-MS/MS. The mice monocolonized with *B. producta* had significantly elevated levels of dVB in the serum, liver, and cecal contents compared to a vehicle-treated, germ-free control group (**Figure 5B**). Notably, the concentrations of dVB in the serum and cecum were comparable to a similar study in conventional mice where TML was administered over 3 days by oral gavage.^15^ These results demonstrate that colonization of a single dVB-producing strain is sufficient to produce dVB *in vivo* at levels comparable to a complex community and that short exposure to TML leads to elevated systemic levels of dVB.

**Figure 5.**
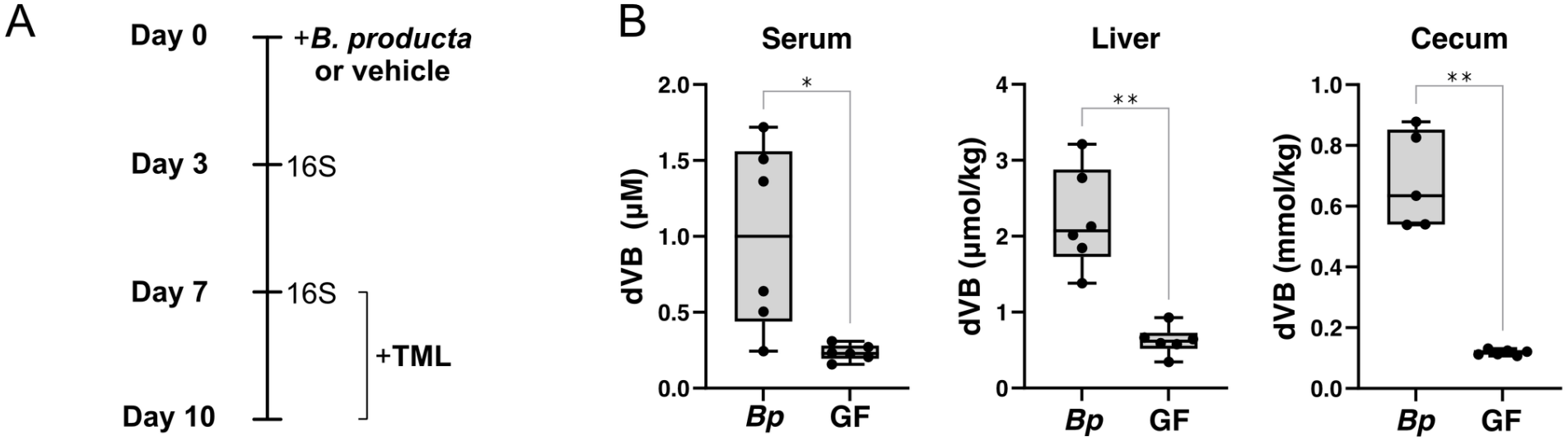
Levels of dVB are elevated in mice monocolonized with *B. producta*. **(A)** Timeline overview of gnotobiotic mouse study with a total of 12 germ-free mice (6-8 weeks old). **(B)** Quantification of dVB by LC-MS/MS in serum, liver, and cecum of mice colonized with *B. producta* (*Bp*) (n=3 male, n=3 female) and vehicle-treated germ-free (GF) mice (n=3 male, n=3 female). Statistical analysis was performed using unpaired Welch’s t-test (*, *p* < 0.05; **, *p* < 0.01).

### The *dvb* genes and encoding bacteria are associated with dVB levels in humans

To investigate dVB biosynthesis in the human gut, we analyzed paired metagenomic and metabolomic datasets from three cohorts: HMP2, Micro-N, and MetaCardis.^21,50,51^ We quantified the abundance of three different genes from the *dvb* gene cluster (*dvbA, dvbC, dvbF*) in stool metagenomes and observed good correlations within samples between the three genes representing each enzyme in the pathway (**Figure S9**). The prevalence of the *dvb* genes varied from 25% to 84% between the three cohorts (**Figure 6A**), which may reflect biological differences (e.g., gender, age, country of origin, disease) or technical differences, such as sequencing depth. In contrast, *davB* was only detected in ∼1% of samples in all cohorts (**Figure 6A**). The significantly higher prevalence of the *dvb* genes compared to *davB* suggests that this pathway is more relevant for dVB production in the human host.

**Figure 6.**
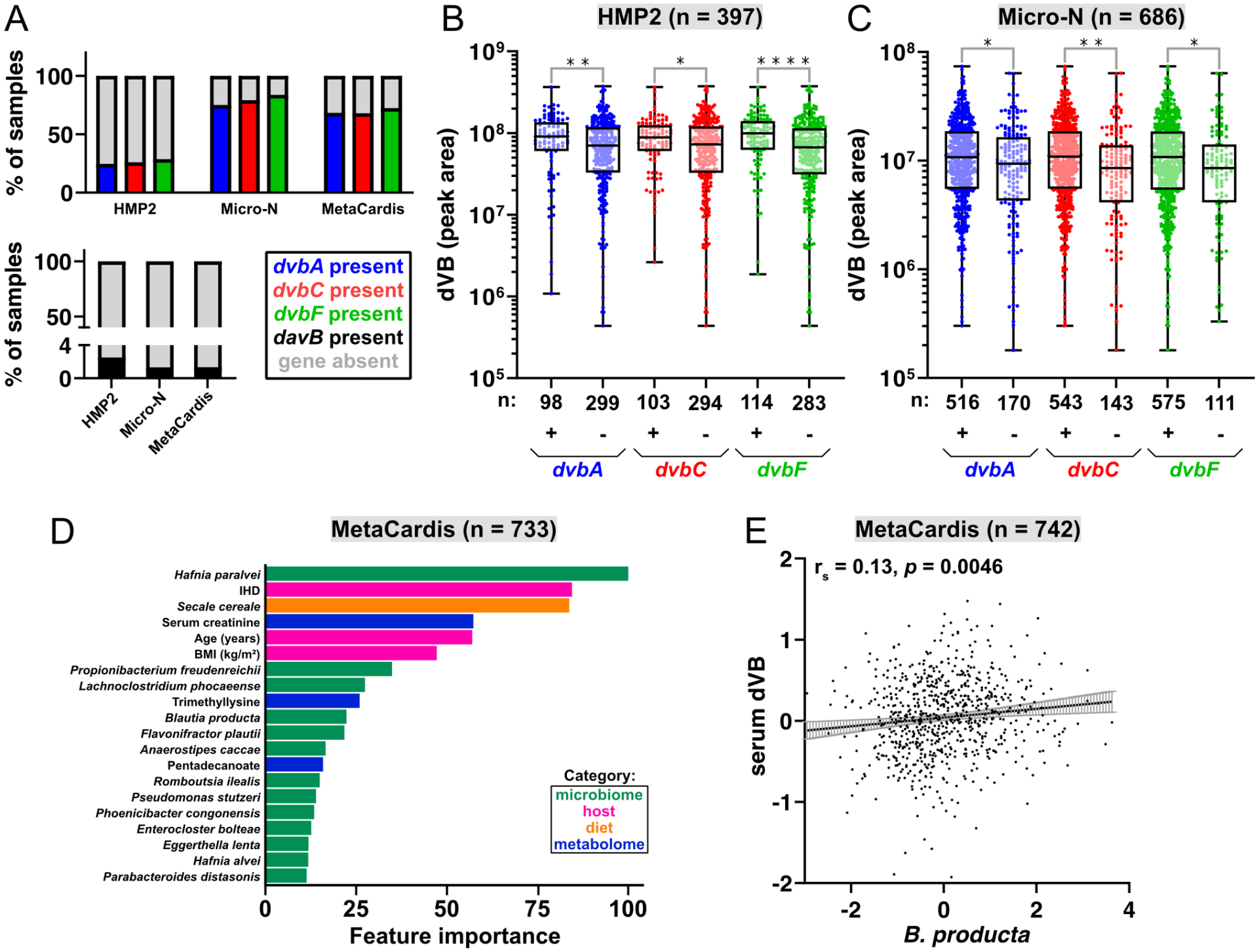
dVB levels are correlated with *dvb* genes and *B. producta* in human multi-omic datasets. **(A)** Prevalence of *dvb* and *dav* genes in human stool metagenomes. **(B-C)** Stool dVB levels in samples with or without the *dvb* genes from the HMP2 **(B)** and Micro-N **(C)** cohorts. Asterisks indicate significance from Mann-Whitney U test (* *p* < 0.05, ** *p* < 0.01, *** *p* < 0.001, **** *p* < 0.0001). **(D)** Top 20 predictive features of serum dVB levels in a random forest model trained on data from the MetaCardis cohort. The model included gut bacterial taxa, serum TML, creatinine, pentadecanoate, MEDI-derived food items, and other covariates (number of features = 625). **(E)** Correlation of serum dVB abundance and *B. producta* abundance in stool metagenomes of the MetaCardis cohort with a linear regression model. Metabolite and microbial abundance values were log-transformed and z-scaled. The linear fit is shown as a solid line (β = 0.040, *p* = 0.019), and the error bars represent 95% CI. Statistical analysis was performed using Spearman’s rank correlation.

Using two cohorts with paired stool metagenomics and metabolomics data (HMP2 and Micro-N), we evaluated correlations between the presence of the *dvb* genes and stool metabolite levels. In both cohorts, we found that dVB was significantly higher when the *dvb* genes were present compared to samples in which the *dvb* genes were not detected (**Figure 6B-C)**. We also observed that dVB and TML levels are positively correlated, but only in samples with the *dvb* genes present (**Figure S10A-B**). This conditional relationship between the precursor and product indicates that dVB production depends on the biosynthetic pathway encoded by these genes. This stool multi-omic analysis supports the conclusion that the *dvb* gene cluster is responsible for dVB biosynthesis in the human gut microbiota.

We then used the MetaCardis cohort with paired stool metagenomics and serum metabolomics data to assess the correlation between this pathway and circulating dVB levels. In contrast to our findings with paired stool datasets, there was not a statistically significant correlation between the presence or abundance of *dvb* genes and dVB levels in serum (**Figure S11A-B**). Additionally, the correlation between serum dVB and TML metabolites was not statistically significant in samples with or without the *dvb* genes (**Figure S11C**). Considering that many factors may influence circulating metabolite levels, we applied a random forest regression model to identify microbial taxa, dietary, and host factors predictive of serum dVB (**Figure 6D**). The random forest model overall explained 23.5% variance in serum dVB, with a root mean squared error (RMSE) of 0.428 when compared against the held-out test set (**Figure S11D**). Multiple host factors were among the top 10 predictive model features, including metabolic syndrome (i.e., ischemic heart disease, BMI), age, and kidney function (i.e., serum creatinine levels). Two dietary features, pentadecanoate and rye (*Secale cereale*), were also present in the top 20 list. Pentadecanoate is a dietary biomarker for milk consumption,^52,53^ which likely reflects the known presence of dVB in dairy.^36^ The significance of dairy consumption is also supported by the importance of *Hafnia paralvei*, a foodborne microbe prevalent in dairy and fermented products,^54^ in the model. In contrast, rye does not contain dVB itself, but rather, has high amounts of the precursor TML.^37,39^ In addition, serum TML was also identified as an important model feature, supporting the role of gut microbial TML metabolism in dVB production. Notably, *B. producta* was included among the top 10 model features, indicating that this specific TML-metabolizer may have a significant impact on circulating dVB levels in humans. To further explore this observation, we evaluated correlations between serum dVB levels and the abundance of each organism encoding the *dvb* gene cluster (**Table S5**). We found that *B. producta* ATCC 27340 was uniquely associated with serum dVB levels (Spearman’s ρ = 0.13, *p* = 0.00056, *q* = 0.0095) (**Figure 6E, Table S7**), even when adjusting for age, sex, and serum pentadecanoate as covariates (Spearman’s ρ = 0.10, *p* = 0.0046, *q* = 0.083). This result is consistent with analysis of a large independent Swedish cohort (n = 8,583), which reported significant correlations between two *B. producta* strains and serum dVB levels (Spearman’s ρ = 0.08, *p* = 5.4 × 10^-13^, *q* = 1.6 × 10^-11^; Spearman’s ρ = 0.06, *p* = 1.4 × 10^-7^, *q* = 1.9 × 10^-6^).^11^ Together, these analyses support the role of *B. producta* as a key contributor to host dVB levels.

We also used the MetaCardis serum metabolomics dataset to further investigate the relationship between dVB biosynthesis and fatty acid metabolism. Previous studies have reported that mice treated with exogenous dVB have lower plasma levels of carnitine and acylcarnitines.^15–17^ Conversely, higher levels of dVB were associated with higher carnitine and short-chain acylcarnitine levels in human urine.^15^ In line with the latter study, we found a significant positive correlation between serum dVB and carnitine levels in the MetaCardis dataset (**Figure S12A**), which may result from dVB inhibition of OCTN2 preventing carnitine uptake into cells. In addition, dVB levels were positively correlated with many short- and medium-chain acylcarnitines (**Table S8**) and plasma triglycerides (**Figure S12B**), potentially reflecting limited intracellular carnitine for fatty acid degradation.

Finally, we evaluated the relationship between dVB biosynthesis and metabolic syndrome in the MetaCardis cohort. Despite elevated dVB levels in individuals with high BMI, diabetes, and cardiometabolic disease (**Figure S13A-C)**, the *dvb* genes and organisms were not directly correlated with these host conditions (**Figure S13D-I, S14A-C**). However, a multiple regression interaction analysis revealed that BMI influences the strength of the correlation between serum dVB levels and *B. producta* abundance **(Figure S14D)**, where the association is stronger in individuals with higher BMI. We also found that *B. producta* was most strongly associated with dVB in women with diabetes, and the interaction effect was statistically significant compared to men without diabetes (*q* = 0.047) (**Figure S14E**). Overall, these results suggest a complex interplay between *B. producta*, dVB, sex, and metabolic syndrome.

## DISCUSSION

The gut microbiota has strong associations with human metabolic syndrome, including diabetes, obesity, steatotic liver disease, and cardiometabolic disease.^17,21^ Microbiome and metabolome compositions are distinct in these diseases and predictive of disease status.^20,21,55–70^ Furthermore, specific gut microbial metabolites are able to modulate host metabolism, endocrine signaling, and inflammation, which may contribute to metabolic disease risk or pathogenesis.^3^ However, the origins of these metabolites are often unknown, hindering our understanding of their role in disease and our ability to target them to improve metabolic health. In this work, we have uncovered the origins of dVB, a gut microbial metabolite with strong links to metabolic disease. We identified a previously unrecognized group of anaerobic bacteria and an unknown pathway for TML metabolism that contribute to host dVB levels. We leveraged this knowledge to advance our understanding of the link between dietary TML, microbial dVB, and human metabolic disease.

Quaternary amines are an important class of metabolites that link the gut microbiota to cardiometabolic disease. Previous work has primarily focused on dietary quaternary amines (e.g., choline, carnitine, γ-butyrobetaine) as precursors to trimethylamine *N*-oxide (TMAO),^71–82^ which is strongly associated with cardiovascular disease.^83,84^ However, both TML and dVB are quaternary amines that have been identified as indicators of heart disease risk and mortality independent of TMAO.^20,21,38,82,85–91^ In fact, the current evidence suggests that TML and dVB are not major contributors to host TMAO levels. For example, TML administration to mice does not increase plasma TMAO levels but rather leads to significant increases in systemic dVB.^17,38^ Our results support growing evidence that TML is primarily converted to dVB by gut bacteria. We find that this metabolic function is prevalent in human fecal samples and metagenomes and that dVB levels are elevated in gnotobiotic mice when fed TML. Together, this work emphasizes the importance of microbial metabolism of dietary quaternary amines beyond TMA generation.

We have discovered that human gut *Lachnospiraceae* bacteria metabolize the quaternary amine TML to dVB using a Stickland-like biochemical pathway. Amino acid Stickland fermentation is a hallmark of specific groups of Clostridia,^42,43,46^ involving oxidation of one amino acid coupled to reduction of a second amino acid for energy generation via ATP production. Genomic analyses have only recently identified members of the *Lachnospiraceae* family of Clostridia as potential Stickland fermenters based on the presence of amino acid reductase enzymes.^42,91,92^ Reduction of proline and glycine has been confirmed in several species;^92^ however, the oxidative branch of this metabolism has not been investigated in *Lachnospiraceae*, nor has energy production from amino acid fermentation been confirmed. Our discovery that members of the *Lachnospiraceae* family metabolize TML via Stickland-like oxidation raises an intriguing possibility that non-canonical amino acids could be used as substrates for this mode of bacterial energy production. The observation that *dvb* gene expression is tightly regulated by the presence of TML also indicates that this substrate is metabolized by a dedicated set of enzymes, rather than promiscuous enzymes that natively act on canonical amino acids. Although it remains to be established whether the *Lactonifactor* and *Blautia* species indeed couple TML metabolism to energy production, our work sets a precedent for similar biochemical transformations occurring in non-traditional Stickland fermenters and using non-canonical amino acid substrates.

The pathway for TML metabolism to dVB discovered in this work is exclusively found in the *Blautia* and *Lactonifactor* genera from the *Lachnospiraceae* family. This family of anaerobic bacteria is prevalent in the human gut microbiota and has remarkable genetic and functional diversity.^93^ Thus, it is not surprising that the *dvb* gene cluster is encoded in only two of 14 genera of human-associated *Lachnospiraceae*. These genes are uniformly present in the *Lactonifactor* genus, likely due to the limited number of isolates with high genomic similarity. However, our metagenomic analysis reveals low prevalence of *Lactonifactor* bacteria in the human gut microbiota, which may be partially due to its low abundance. In contrast, *Blautia* species are more prevalent in the human gut microbiota, but this metabolic function is not conserved within the *Blautia* genus. In addition, the dVB production levels vary between species and strains that encode the *dvb* gene cluster, which may indicate differences in enzyme regulation and/or activity. These findings highlight the critical need to link metabolites to specific bacterial genes and enzymes for precise functional analysis of the human gut microbiome.

Our multi-omic analysis suggests that TML metabolism by *Lachnospiraceae* is likely a predominant mechanism for dVB production in the human gut microbiota. While previous reports have attributed dVB biosynthesis to promiscuous activity of the DavAB enzymes,^16,17^ these genes are not prevalent in commensal gut bacterial genomes and human metagenomes. In contrast, the *dvb* genes identified in this work are both prevalent and associated with higher levels of dVB in human stool. We further demonstrate that this pathway leads to elevated systemic levels of dVB in gnotobiotic mice. However, the microbial contribution to circulating dVB levels in humans appears to be more complex. The levels of dVB in serum are not significantly correlated with the presence or abundance of the *dvb* genes collectively, but rather a single dVB-producing organism, *B. producta*. Notably, *B. producta* produces significantly higher levels of dVB in cell culture compared to other *Blautia* species. Together, these results strongly support the relevance of this metabolic pathway for dVB biosynthesis in the human gut microbiome.

In addition to the gut microbiome, dietary and host factors are also associated with serum dVB. Multiple analyses of the human metabolome have identified diet, rather than the microbiome or host genetics, as the dominant factor explaining interindividual variation in serum dVB levels.^10,20^ Indeed, the presence of rye in the diet, as well as and serum TML and pentadecanoate, were identified as important features for prediction of dVB levels using a random forest regression model. TML is abundant in whole-grain foods such as rye, and studies in both humans and mice have shown that a whole-grain diet leads to elevated plasma dVB levels, consistent with our findings.^29,39^ Additionally, we show that high levels of TML are associated with elevated dVB in stool, indicating that precursor availability may be a limiting factor. We also observe that a milk biomarker metabolite, pentadecanoate, is strongly correlated with serum dVB levels, consistent with the presence of dVB in ruminant dairy products.^36^ In addition to diet, the lack of correlation between serum dVB and *dvb* genes may indicate that potential host factors (e.g., absorption from intestine, cellular uptake, urinary excretion) affect the circulating concentrations of this metabolite. Furthermore, host factors appear to influence the microbiome contribution to serum dVB levels. For example, individuals with higher BMI and women with diabetes have a stronger correlation between *B. producta* and dVB. These conditional effects suggest that the elevated dVB levels observed in the context of metabolic disease are likely the result of a complex interplay between host, dietary, and microbiome factors.

The discovery that *Blautia* species produce a metabolite associated with human metabolic disease is noteworthy because these gut commensals have conflicting links to metabolic syndrome. Several studies have reported increased levels of *Blautia* in individuals with T2D.^94^ In contrast, a cross-sectional study of Japanese adults found that *Blautia* were inversely correlated with obesity and T2D,^95,96^ potentially highlighting demographic differences. Another study showed an increase in *Blautia* with metformin treatment,^97^ also suggesting positive effects of these bacteria in the context of T2D. In fact, *Blautia* species are being considered as potential probiotics for hyperlipidemia, obesity, and diabetes. For example, *B. wexlerae* and *B. producta* have been shown to ameliorate high-fat diet-induced obesity and T2D in mice.^98–101^ Whereas *B. wexlerae* does not encode the *dvb* gene cluster or produce dVB, *B. producta* was identified in this work as a key dVB-producing organism, suggesting that it may have both beneficial and harmful effects in the context of human metabolic disease. Considering these contradictory findings, future work should focus on clarifying the link between specific *Blautia* species and human metabolic disease. More broadly, functional inferences from genus or even species level analyses of the human gut microbiome should be considered with caution.

The identification of the bacteria and genes involved in dVB production also provides direct targets to manipulate this metabolism. Previous untargeted interventions have shown that dVB levels are reduced with inulin supplementation in a human dietary study^102^ and with the addition of *Akkermansia muciniphila* to human fecal consortia and mice.^103,104^ Here, we demonstrate that the small molecule nitazoxanide, which targets an essential biosynthetic enzyme, can inhibit dVB production in human gut bacteria. Because nitazoxanide is a broad-spectrum inhibitor of OFORs,^48,49^ this molecule would likely interfere with central metabolic pathways in a wide range of bacteria and would not be appropriate to selectively interfere with dVB metabolism in a complex microbiome. However, this molecule provides a proof-of-principle for the development of selective small molecule inhibitors as chemical tools to examine the effects of dVB on host biology. In addition, given the links between dVB and metabolic disease, the identification of this biosynthesis pathway and specific dVB-producing bacteria may inform potential microbiome-based therapeutic strategies.

In summary, we have discovered a previously unknown metabolic pathway for dVB production by commensal anaerobic human gut bacteria. We show that bacteria encoding this metabolism are prevalent in the human gut microbiota and important contributors to host dVB levels. This work sets the stage to better understand the role of this gut microbial metabolite in the context of metabolic disease.

## RESOURCE AVAILABILITY

### Lead contact

Further information and requests for resources and reagents should be directed to the lead contact, Lauren Rajakovich.

### Materials availability

All unique/stable reagents generated in this study are available from the lead contact upon request.

### Data and code availability

Gene expression profiling by high-throughput sequencing data have been deposited in the NCBI Gene Expression Omnibus (Accession GSE359005). Any additional information required to reanalyze the data reported in this paper is available from the lead contact upon request.

## ACKNOWLEDGEMENTS

This work was supported by the University of Washington start-up funds, the National Institutes of Health (R35GM150913 to L.J.R.; T32ES015459 to J.J.L.), and the University of Washington Microbiome Interactions and Microbiome Center (mim_c) Trainee Program Award (J.J.L.). We thank the Global Microbiome Conservancy (GMbC – https://www.microbiomeconservancy.org/) leaders and consortium members to provide us access to bacterial isolates for conducting our work. The *P. aeruginosa* PAO1 strain collection is maintained with financial support from the Cystic Fibrosis Foundation (Grant SINGH24R0). We thank Dr. Martin Sadilek and Dr. Brandon Bol in the UW Chemistry Mass Spectrometry Facility for assistance with analytical method development and optimization. We thank Dr. Kyle Asfahl for helpful advice on RNA sample preparation and Dr. Stephen Salipante and the UW Medicine Sequencing Core for library preparation and RNA sequencing. We thank Dr. Jisun Paik and the UW Gnotobiotic Animal Core for gnotobiotic animal care, sample collection, and helpful advice for study design.

## AUTHOR CONTRIBUTIONS

Conceptualization: SCS, LJR; Data curation: SCS; Formal analysis: SCS, JJL, LJR; Funding acquisition: LJR; Investigation: SCS, TJH, NC; Methodology: SCS; Project administration: LJR; Resources: SCS, LJR; Software: SCS, LJR; Supervision: SMG, LJR; Validation: SCS, LJR; Visualization: SCS; Writing (original draft): SCS, LJR; Writing (review & editing): SCS, TJH, NC, JJL, SMG, LJR

## STAR METHODS

Detailed methods are provided in the online version of this paper and include the following:

- KEY RESOURCE TABLE
- EXPERIMENTAL MODEL AND STUDY PARTICIPANT DETAILS

- Bacterial strains and culture conditions
- Human fecal samples
- Gnotobiotic mice study
- METHOD DETAILS

- Bacterial isolation from human fecal sample
- Synthesis of TMC and TMKL
- Preparation of resting cell suspensions and cell lysates for metabolite analysis
- Metabolite extraction from bacterial cultures, resuspensions, and lysates
- Metabolite detection and quantification by LC-MS/MS
- Comparative genomics analysis
- Comparative transcriptomics analysis
- Plasmid cloning, heterologous protein expression, and biochemical assays
- Phylogenetic tree analysis
- Metabolite extractions from mouse samples
- Analysis of human multi-omic data
- QUANTIFICATION AND STATISTICAL ANALYSIS

## SUPPLEMENTAL INFORMATION

Supplemental Information includes additional experimental methods and results, Supplemental Figures S1-S15, and Supplemental Tables S1-S12.

## KEY RESOURCES TABLE

| REAGENT or RESOURCE | SOURCE | IDENTIFIER |
|---|---|---|
| Bacterial and virus strains |  |  |
| *Escherichia coli* DH10B | New England Biolabs | Cat# C3019 |
| *Escherichia coli* BL21 (DE3) | New England Biolabs | Cat# C2527 |
| *Escherichia coli* K12 MG1665 | Jorge Marchand (University of Washington) | N/A |
| *Enterococcus faecalis* | ATCC | ATCC 29212 |
| *Bifidobacterium longum* | BEI Resources | 44B |
| *Enterococcus hirae* | Global Microbiome Conservancy (GMbC) collection | 3790QQ_0218_002_B5 |
| *Bifidobacterium dentium* | Global Microbiome Conservancy (GMbC) collection | 3790QQ_0218_002_C8 |
| *Bacteroides fragilis* | Global Microbiome Conservancy (GMbC) collection | 3790QQ_0218_002_G10 |
| *Coprococcus comes* | Global Microbiome Conservancy (GMbC) collection | 3401SE_0218_027_F9 |
| *Bacteroides intestinalis* | Global Microbiome Conservancy (GMbC) collection | 8131GG_1118_056_A5 |
| *Bacteroides vulgatus* | Global Microbiome Conservancy (GMbC) collection | 3401SE_0218_027_B2 |
| *Bacteroides uniformis* | Global Microbiome Conservancy (GMbC) collection | 3401SE_0218_027_D3 |
| *Blautia A wexlerae* | Global Microbiome Conservancy (GMbC) collection | N/A |
| *Prevotella copri* | Global Microbiome Conservancy (GMbC) collection | 3401SE_0218_027_D8 |
| *Bacteroides ovatus* | Global Microbiome Conservancy (GMbC) collection | 3401SE_0218_027_F1 |
| *Fusobacterium A varium* | Global Microbiome Conservancy (GMbC) collection | 3790QQ_0218_017_F8 |
| *Ruminococcus faecis* | Global Microbiome Conservancy (GMbC) collection | 3401SE_0218_027_H11 |
| *Butyricimonas virosa* | Global Microbiome Conservancy (GMbC) collection | 3401SE_0218_027_H4 |
| *Clostridium perfringens* | Global Microbiome Conservancy (GMbC) collection | 8144JZ_0517_029_D11 |
| *Clostridium baratii* | Global Microbiome Conservancy (GMbC) collection | 4324HL_0218_028_C11 |
| *Enterobacter cloacae* | Global Microbiome Conservancy (GMbC) collection | 4324HL_0218_028_F10 |
| *Lactobacillus ruminis* | Global Microbiome Conservancy (GMbC) collection | 8144JZ_0517_029_A3 |
| *Enterococcus saccharolyticus* | Global Microbiome Conservancy (GMbC) collection | 8144JZ_0517_029_A7 |
| *Bifidobacterium adolescentis* | Global Microbiome Conservancy (GMbC) collection | 8144JZ_0517_029_B4 |
| *Paraclostridium bifermentans* | Global Microbiome Conservancy (GMbC) collection | 8144JZ_0517_029_F10 |
| *Dielma fastidiosa* | Global Microbiome Conservancy (GMbC) collection | N/A |
| *Streptococcus infantarius* | Global Microbiome Conservancy (GMbC) collection | 1462YY_0218_030_C1 |
| *Bacteroides caccae* | Global Microbiome Conservancy (GMbC) collection | 1462YY_0218_030_C7 |
| *Parabacteroides distasonis* | Global Microbiome Conservancy (GMbC) collection | 1462YY_0218_030_F1 |
| *Coprococcus catus* | Global Microbiome Conservancy (GMbC) collection | 1462YY_0218_030_G6 |
| *Barnesiella intestinihominis* | Global Microbiome Conservancy (GMbC) collection | 8131GG_1118_056_B12 |
| *Alistipes putredinis* | Global Microbiome Conservancy (GMbC) collection | 8131GG_1118_056_B8 |
| *Phascolarctobacterium faecium* | Global Microbiome Conservancy (GMbC) collection | N/A |
| *Streptococcus gallolyticus* | Global Microbiome Conservancy (GMbC) collection | N/A |
| *Collinsella aerofaciens* | Global Microbiome Conservancy (GMbC) collection | N/A |
| *Bilophila wadsworthia* | Global Microbiome Conservancy (GMbC) collection | N/A |
| *Ruthenibacterium lactatiformans* | Global Microbiome Conservancy (GMbC) collection | N/A |
| *Cetobacterium A somerae* | Global Microbiome Conservancy (GMbC) collection | 3790QQ_0218_017_C2 |
| *Clostridium symbiosum* | Global Microbiome Conservancy (GMbC) collection | N/A |
| *Eubacterium rectale* | Global Microbiome Conservancy (GMbC) collection | N/A |
| *Dorea formicigenerans* | Global Microbiome Conservancy (GMbC) collection | 1462YY_0218_030_H9 |
| *Roseburia inulinivorans* | Global Microbiome Conservancy (GMbC) collection | N/A |
| *Bacteroides thetaiotaomicron* BIOML-A66 | Broad Institute-OpenBiome Diversity Box | af_0058_0071_a4 |
| *Enterococcus faecium* BIOML-A3 | Broad Institute-OpenBiome Diversity Box | am_0171_0083_h7 |
| *Lactobacillus paracasei* BIOML-A2 | Broad Institute-OpenBiome Diversity Box | av_0103_0073_c8 |
| bacterium BIOML-B1 | Broad Institute-OpenBiome Diversity Box | am_0070_0084_f4 |
| *Enterococcus durans* BIOML-A2 | Broad Institute-OpenBiome Diversity Box | am_0171_0089_c10 |
| *Lactonifactor* sp. BIOML-A5 | Broad Institute-OpenBiome Diversity Box | am_0171_0083_f7 |
| *Bacteroides dorei* BIOML-A1 | Broad Institute-OpenBiome Diversity Box | aa_0143_0002_h6 |
| *Bacteroides eggerthii* BIOML-A1 | Broad Institute-OpenBiome Diversity Box | bj_0095_0018_a1 |
| *Bacteroides caccae* BIOML-A21 | Broad Institute-OpenBiome Diversity Box | af_0058_0067_a5 |
| *Enterococcus avium* BIOML-A1 | Broad Institute-OpenBiome Diversity Box | ao_0067_0069_c1 |
| *Propionibacterium namnetense* BIOML-A1 | Broad Institute-OpenBiome Diversity Box | am_0003_0093_f10 |
| *Streptococcus parasanguinis* BIOML-A1 | Broad Institute-OpenBiome Diversity Box | bf_0095_0070_b2 |
| *Bacteroides fragilis* BIOML-A108 | Broad Institute-OpenBiome Diversity Box | bf_0095_0017_a11 |
| modified *Megasphaera* sp. BIOML-A2 | Broad Institute-OpenBiome Diversity Box | ao_0067_0012_h4 |
| *Bacteroides finegoldii* BIOML-A6 | Broad Institute-OpenBiome Diversity Box | bq_0049_0022_g1 |
| *Bacteroides uniformis* BIOML-A88 | Broad Institute-OpenBiome Diversity Box | cx_0004_0024_b1 |
| *Bifidobacterium pseudocatenulatum* BIOML-A151 | Broad Institute-OpenBiome Diversity Box | ao_0067_0069_a2.2 |
| *Bifidobacterium bifidum* BIOML-A10 | Broad Institute-OpenBiome Diversity Box | av_0103_0046_a10 |
| *Bacillus cereus* BIOML-A1 | Broad Institute-OpenBiome Diversity Box | af_0058_0034_c11.1 |
| *Finegoldia* sp. BIOML-A5 | Broad Institute-OpenBiome Diversity Box | am_0052_0084_f1.1 |
| *Bacteroides cellulosilyticus* | Broad Institute-OpenBiome Diversity Box | aa_0143_0097_A5 |
| *Collinsella aerofaciens* BIOML-A8 | Broad Institute-OpenBiome Diversity Box | aa_0143_0089_h2 |
| *Enterococcus mundtii* BIOML-A4 | Broad Institute-OpenBiome Diversity Box | am_0171_0068_d4 |
| *Bifidobacterium catenulatum* BIOML-A1 | Broad Institute-OpenBiome Diversity Box | bf_0095_0070_h2.1A |
| *Bacteroides faecis* BIOML-A3 | Broad Institute-OpenBiome Diversity Box | aa_0143_0089_f9 |
| *Citrobacter amalonaticus* BIOML-A6 | Broad Institute-OpenBiome Diversity Box | ao_0067_0062_a8 |
| *Escherichia coli* BIOML-A439 | Broad Institute-OpenBiome Diversity Box | cx_0004_0072_b8 |
| *Lactobacillus rhamnosus* BIOML-A3 | Broad Institute-OpenBiome Diversity Box | aa_0143_0087_g1 |
| *Enterococcus faecalis* BIOML-A1 | Broad Institute-OpenBiome Diversity Box | av_0103_0014_c3 |
| *Bifidobacterium dentium* BIOML-A1 | Broad Institute-OpenBiome Diversity Box | cx_0004_0053_g2 |
| *Coprobacter fastidious* | Broad Institute-OpenBiome Diversity Box | aa_0143_0097_A9 |
| *Parabacteroides merdae* BIOML-A10 | Broad Institute-OpenBiome Diversity Box | af_0058_0067_h2 |
| *Bacteroides stercoris* BIOML-A18 | Broad Institute-OpenBiome Diversity Box | cx_0004_0024_f1 |
| *Ruminococcus torques* BIOML-A7 | Broad Institute-OpenBiome Diversity Box | bq_0049_0054_a4 |
| *Streptococcus* sp. BIOML-A1 | Broad Institute-OpenBiome Diversity Box | bf_0095_0017_d5 |
| *Lactobacillus ruminis* BIOML-A8 | Broad Institute-OpenBiome Diversity Box | av_0103_0014_f10 |
| *Bacteroides salyersiae* BIOML-A30 | Broad Institute-OpenBiome Diversity Box | bk_0021_0020_d1 |
| *Bacteroides xylanisolvens* BIOML-A68 | Broad Institute-OpenBiome Diversity Box | bj_0095_0063_g5 |
| *Bifidobacterium longum* BIOML-A2 | Broad Institute-OpenBiome Diversity Box | af_0058_0067_a1 |
| *Ruthenibacterium lactatiformans* BIOML-A6 | Broad Institute-OpenBiome Diversity Box | am_0070_0084_c5 |
| *Coprococcus eutactus* | Broad Institute-OpenBiome Diversity Box | aa_0143_0097_E12 |
| *Faecalitalea cylindroides* BIOML-A1 | Broad Institute-OpenBiome Diversity Box | am_0025_0083_c10 |
| *Enterococcus raffinosus* BIOML-A1 | Broad Institute-OpenBiome Diversity Box | am_0224_0084_e7 |
| *Enterococcus hirae* BIOML-A48 | Broad Institute-OpenBiome Diversity Box | an_0080_0067_a11 |
| *Bacteroides ovatus* BIOML-A3 | Broad Institute-OpenBiome Diversity Box | af_0058_0006_c3 |
| *Bacteroides intestinalis* BIOML-A1 | Broad Institute-OpenBiome Diversity Box | bf_0095_0063_a1 |
| *Bifidobacterium adolescentis* BIOML-A117 | Broad Institute-OpenBiome Diversity Box | ao_0067_0069_a1 |
| *Proteus mirabilis* BIOML-A1 | Broad Institute-OpenBiome Diversity Box | am_0003_0093_d11 |
| *Paeniclostridium sordellii* BIOML-A2 | Broad Institute-OpenBiome Diversity Box | av_0103_0069_f8 |
| *Clostridium innocuum* BIOML-A4 | Broad Institute-OpenBiome Diversity Box | cx_0004_0077_d1.2 |
| *Clostridium beijerinckii* BIOML-A5 | Broad Institute-OpenBiome Diversity Box | av_0103_0014_e7.1 |
| *Clostridium butyricum* BIOML-A1 | Broad Institute-OpenBiome Diversity Box | bj_0095_0031_f8.1 |
| *Blautia massiliensis* BIOML-A4 | Broad Institute-OpenBiome Diversity Box | af_0058_0067_h4.1 |
| *Blautia wexlerae* BIOML-A16 | Broad Institute-OpenBiome Diversity Box | af_0058_0067_e6 |
| *Eubacterium* sp. BIOML-A2 | Broad Institute-OpenBiome Diversity Box | am_0171_0068_d5 |
| *Roseburia intestinalis* | Broad Institute-OpenBiome Diversity Box | aa_0143_098_d11 |
| *Pseudomonas aeruginosa* | Held, K.; et. al.<sup>4</sup> (SI) | PAO1 |
| *Pseudomonas aeruginosa* Δ*PA5277* | Held, K.; et. al.<sup>4</sup> (SI) | PW9885 |
| *Pseudomonas aeruginosa* Δ*PA4839* | Held, K.; et. al.<sup>4</sup> (SI) | PW9138 |
| *Pseudomonas aeruginosa* Δ*PA4519* | Held, K.; et. al.<sup>4</sup> (SI) | PW8609 |
| *Pseudomonas aeruginosa* Δ*PA1346* | Held, K.; et. al.<sup>4</sup> (SI) | PW3449 |
| *Pseudomonas aeruginosa* Δ*PA0299* | Held, K.; et. al.<sup>4</sup> (SI) | PW1549 |
| *Pseudomonas aeruginosa* Δ*PA0221* | Held, K.; et. al.<sup>4</sup> (SI) | PW1389 |
| *Pseudomonas aeruginosa* Δ*PA480.* | Held, K.; et. al.<sup>4</sup> (SI) | PW9081 |
| *Pseudomonas aeruginosa* Δ*PA5313* | Held, K.; et. al.<sup>4</sup> (SI) | PW9955 |
| *Pseudomonas aeruginosa* Δ*PA0132* | Held, K.; et. al.<sup>4</sup> (SI) | PW1217 |
| *Pseudomonas aeruginosa* Δ*PA0420* | Held, K.; et. al.<sup>4</sup> (SI) | PW1770 |
| *Pseudomonas aeruginosa* Δ*PA0266* | Held, K.; et. al.<sup>4</sup> (SI) | PW1480 |
| *Pseudomonas aeruginosa* Δ*PA2413* | Held, K.; et. al.<sup>4</sup> (SI) | PW5064 |
| *Pseudomonas aeruginosa* Δ*PA0530* | Held, K.; et. al.<sup>4</sup> (SI) | PW1971 |
| *Pseudomonas aeruginosa* Δ*PA4088* | Held, K.; et. al.<sup>4</sup> (SI) | PW7916 |
| *Pseudomonas aeruginosa* Δ*PA5523* | Held, K.; et. al.<sup>4</sup> (SI) | PW10357 |
| *Pseudomonas aeruginosa* Δ*PA4722* | Held, K.; et. al.<sup>4</sup> (SI) | PW8959 |
| *Pseudomonas aeruginosa* Δ*PA2828* | Held, K.; et. al.<sup>4</sup> (SI) | PW8944 |
| *Pseudomonas aeruginosa* Δ*PA3659* | Held, K.; et. al.<sup>4</sup> (SI) | PW5738 |
| *Pseudomonas aeruginosa* Δ*PA1654* | Held, K.; et. al.<sup>4</sup> (SI) | PW7188 |
| *Pseudomonas aeruginosa* Δ*PA3798* | Held, K.; et. al.<sup>4</sup> (SI) | PW3943 |
| *Pseudomonas aeruginosa* Δ*PA2531* | Held, K.; et. al.<sup>4</sup> (SI) | PW7430 |
| *Pseudomonas aeruginosa* Δ*PA1417* | Held, K.; et. al.<sup>4</sup> (SI) | PW5243 |
| *Pseudomonas aeruginosa* Δ*PA3506* | Held, K.; et. al.<sup>4</sup> (SI) | PW3576 |
| *Pseudomonas aeruginosa* Δ*PA2035* | Held, K.; et. al.<sup>4</sup> (SI) | PW6932 |
| *Pseudomonas aeruginosa* Δ*PA2108* | Held, K.; et. al.<sup>4</sup> (SI) | PW4519 |
| *Pseudomonas aeruginosa* Δ*PA4976* | Held, K.; et. al.<sup>4</sup> (SI) | PW4628 |
| *Pseudomonas aeruginosa* Δ*PA4977* | Held, K.; et. al.<sup>4</sup> (SI) | PW9885 |
| *Pseudomonas aeruginosa* Δ*PA1818* | Held, K.; et. al.<sup>4</sup> (SI) | PW9138 |
| Biological samples |  |  |
| Human fecal samples | Finch Therapeutics and OpenBiome | N/A |
| Chemicals, peptides, and recombinant proteins |  |  |
| DvbA | This study | N/A |
| DvbBCDE | This study | N/A |
| DvbF | This study | N/A |
| AruH | This study | N/A |
| Trimethyllysine (TML) | Sigma Aldrich | Cat# T1660 |
| 13C3-TML | Sigma Aldrich | Cat# 759848 |
| 4-carboxy-N,N,N-trimethyl-1-butanaminium chloride (dVB) | Enamine LLC | Cat# EN300-6730150 |
| Trimethylcadaverine (TMC) | This study | N/A |
| (5-Bromopentyl)trimethylammonium bromide | Sigma Aldrich | Cat# 523461 |
| Ammonium hydroxide solution | Sigma Aldrich | Cat# 221228 |
| Trimethylketolysine (TMKL) | This study | N/A |
| Glycine betaine | Sigma Aldrich | Cat# B2629 |
| Pyruvate | Sigma Aldrich | Cat# P2256 |
| Pyridoxal 5'-phosphate (PLP) | Sigma Aldrich | Cat# P9255 |
| Alanine | Sigma Aldrich | Cat# A7627 |
| L-carnitine | Sigma Aldrich | Cat# C0283 |
| Methyl viologen | Sigma Aldrich | Cat# 856177 |
| Nicotinamide adenine dinucleotide (NAD) | Sigma Aldrich | Cat# 10127981001 |
| Coenzyme A sodium salt hydrate (CoA) | Sigma Aldrich | Cat# C3144 |
| Nitazoxanide (NTZ) | Sigma Aldrich | Cat# PHR2888 |
| Lysine | Sigma Aldrich | Cat# L5501 |
| 5-Aminovaleric acid (5-AVA) | Sigma Aldrich | Cat# 123188 |
| Arginine | Sigma Aldrich | Cat# A5006 |
| Reinforced clostridial medium (RCM) | Difco | Cat# 218081 |
| Brain-Heart Infusion broth (BHI) | Difco | Cat# 211059 |
| Luria Broth (LB) | Fisher | Cat# BP9722-2 |
| MRS Broth | Fisher | Cat# DF0881-17-5 |
| Agar powder | Fisher | Cat# BP9744-2 |
| Potassium phosphate (monobasic) | Sigma Aldrich | Cat# P0662 |
| Potassium phosphate (dibasic) | Sigma Aldrich | Cat# P3786 |
| Menadione (vitamin K3) | Sigma Aldrich | Cat# M5625 |
| Magnesium sulfate heptahydrate | Sigma Aldrich | Cat# 63138 |
| Sodium carbonate | Sigma Aldrich | Cat# S7795 |
| Sodium chloride | Fisher Scientific | Cat# BP35810 |
| Iron (II) sulfate heptahydrate | Sigma Aldrich | Cat# F7002 |
| Calcium chloride dihydrate | JT Baker | Cat# 1332-01 |
| Histidine | Sigma Aldrich | Cat# H8000 |
| Hemin | Sigma Aldrich | Cat# H9039 |
| Propionic acid | Sigma Aldrich | Cat# 402907 |
| Butyric acid | Sigma Aldrich | Cat# B103500 |
| Isovaleric acid | Sigma Aldrich | Cat# 129542 |
| Tween80 | Sigma Aldrich | Cat# P1754 |
| Tryptone | VWR Scientific | Cat# 76628-732 |
| Meat extract | VWR Scientific | Cat# 61001-514 |
| L-cysteine | Sigma Aldrich | Cat# 168149 |
| D+Glucose | Sigma Aldrich | Cat# G8270 |
| D-(+)-maltose monohydrate | VWR Scientific | Cat# 97062-604 |
| ATCC Trace Mineral Supplement | Amer Type Culture Collection | Cat# MD-TMS |
| ATCC Vitamin Supplement | Amer Type Culture Collection | Cat# MD-VS |
| Resazurin sodium salt | Sigma Aldrich | Cat# R7017 |
| Bacto Peptone | Fisher Scientific | Cat# DF0118-17-0 |
| Beef Extract Powder | Fisher Scientific | Cat# B12303 |
| Sodium fumarate dibasic | Sigma Aldrich | Cat# F1506 |
| Nuclease free water | New England Biolabs | Cat# B1500S |
| Critical commercial assays |  |  |
| Direct-zol RNA Miniprep Kit | Zymo | Cat# R2050 |
| RNA Clean and Concentrator | Zymo | Cat# R1017 |
| Monarch Spin gDNA Extraction Kit | Monarch | Cat# 76339-770 |
| Monarch Plasmid Miniprep Kit | Monarch | Cat# 102971-696 |
| Q5 High-Fideltiy 2X Master Mix | Monarch | Cat# 102500-132 |
| Monarch Spin PCR and DNA Cleanup Kit | Monarch | Cat# 102971-672 |
| Gibson Assembly Master Mix | New England Biolabs | Cat# E2611L |
| Illumina Stranded Total RNA Prep with Ribo-Zero Plus | Illumina | Cat# 20040525 |
| NextSeq 500/550 Mid Output Kit v2.5 (300 Cycles) | Illumina | Cat# 20024905 |
| Deposited data |  |  |
| Raw and processed RNAseq data | This paper | GEO: GSE359005 |
| HMP2 stool metagenomics | Sequence Read Archive | PRJNA398089 |
| Micro-N stool metagenomics | Sequence Read Archive | PRJNA1246224 |
| MetaCardis stool metagenomics | European Nucleotide Archive | PRJEB37249, PRJEB38742, PRJEB41311, PRJEB46098 |
| HMP2 stool metabolomics | Metabolomics Workbench | PR000639 |
| Micro-N stool metabolomics | BIOM-Mass Data Portal | MLSC_Btb |
| MetaCardis stool metabolomics | MassIVE | MSV000088042, MSV000088043 |
| *Blautia sp.* OF01-4LB genome | NCBI | GCA_003478165.1 |
| *Blautia sp.* AF13-16 genome | NCBI | GCA_003479705.1 |
| *Blautia celeris* NSJ-34 genome | NCBI | GCA_014287615.1 |
| *Clostridia bacterium* UC5.1-1D4 VE303-05 genome | NCBI | GCA_023008385.1 |
| *Blautia parvula* NBRC 113351 genome | NCBI | GCA_020215665.1 |
| *Blautia producta* ATCC 27340 genome | NCBI | GCA_000373885.1 |
| *Blautia marasmi* MGYG-HGUT-02437 genome | NCBI | GCA_902387025.1 |
| *Firmicutes bacterium* OM04-13BH genome | NCBI | GCA_003481745.1 |
| *Blautia stercoris* 3_YM_SP_D4_24.mj genome | NCBI | GCA_014385405.1 |
| *Blautia massiliensis* MSK.9.19 genome | NCBI | GCA_013304965.1 |
| *Blautia massiliensis* MSK.22.56 genome | NCBI | GCA_013301805.1 |
| *Blautia massiliensis* MSK.22.60 genome | NCBI | GCA_013305025.1 |
| *Ruminococcus sp.* OF03-6AA genome | NCBI | GCA_003460665.1 |
| *Ruminococcus sp.* AM36-5 genome | NCBI | GCA_003461925.1 |
| *Ruminococcus sp.* OM08-9BH genome | NCBI | GCA_003462425.1 |
| *Ruminococcus sp.* AM41-10BH genome | NCBI | GCA_003461885.1 |
| *Blautia sp.* MSK.20.85 genome | NCBI | GCA_013317245.1 |
| *Lactonifactor sp.* BIOML-A5 genome | NCBI | GCA_009677585.1 |
| Experimental models: Cell lines |  |  |
| N/A |  |  |
| Experimental models: Organisms/strains |  |  |
| Germ-free (GF) Swiss Webster mice | Gnotobiotic Animal Core (GNAC) at the University of Washington | N/A |
| Oligonucleotides |  |  |
| See Table S10 |  | N/A |
| Recombinant DNA |  |  |
| pET28a-*aruH* | This study | N/A |
| pET28a-*dvbA* | This study | N/A |
| pET28a-*dvbBCDE* | This study | N/A |
| pET28a-*dvbF* | This study |  |
| Software and algorithms |  |  |
| FastQC v0.12.1 | Andrews, S., et. al.<sup>105</sup> | https://github.com/s-andrews/fastqc |
| Cutadapt v4.6 | Martin, M., et. al.<sup>106</sup> | https://github.com/marcelm/cutadapt |
| Salmon v1.10.1 | Patro, R., et. al.<sup>107</sup> | https://github.com/COMBINE-lab/salmon |
| DESeq2 v1.51.3 | Love, M.I., et. al.<sup>108</sup> | https://github.com/thelovelab/DESeq2 |
| Integrated Microbial Genomes & Microbiomes (IMG/M) | Joint Genome Institute (JGI) | https://img.jgi.doe.gov/ |
| MAFFT for multiple sequence alignment v7 | Katoh, K., et. al.<sup>109</sup> | https://mafft.cbrc.jp/alignment/server/index.html |
| IQ-TREE v3.0.1 | Wong, T.K.F., et. al.<sup>110</sup> | https://iqtree.github.io/ |
| Interactive Tree of Life (iTOL) | Letunic, I., et. al.<sup>111</sup> | https://itol.embl.de/ |
| Bowtie2 v2.5.2 | Langmead, B., et. al.<sup>112</sup> | https://github.com/BenLangmead/bowtie2 |
| SAMtools v1.18 | Li, H., et. al.<sup>113</sup> | https://github.com/samtools/samtools |
| FASTP v1.1.0 | Chen, S., et. al.<sup>114</sup> | https://github.com/opengene/fastp |
| Kraken2 (v2.1.2)/Bracken (v2.6.0) | Lu, J., et. al.<sup>115</sup> | https://github.com/DerrickWood/kraken2 |
| R v4.5.1 | Reference 130 | https://www.r-project.org/ |
| Caret v7.0-1 | Kuhn, M., et. al.<sup>116</sup> | https://github.com/topepo/caret |
| Ranger v0.18.0 | Wright, M.N., et. al.<sup>117</sup> | https://github.com/imbs-hl/ranger |
| Vip v0.4.6 | Greenwell, B.M., et. al.<sup>118</sup> | https://github.com/bgreenwell/vip |

## EXPERIMENTAL MODEL AND SUBJECT DETAILS

### Bacterial strains and culture conditions

Bacterial strains used in this study are listed in the key resources table. Bacterial isolates were obtained from the Broad Institute-OpenBiome (BIO-ML) Diversity Box, the Global Microbiome Conservancy (GMbC), Leibniz Institute DSMZ – German Collection of Microorganisms and Cell Cultures GmbH (DSMZ), American Type Culture Collection (ATCC), and the Biodefense and Emerging Infections Research Resources Repository (BEI Resources). Bacterial isolates obtained from the Global Microbiome Conservancy (GMbC - https://www.microbiomeconservancy.org/) originated from cohort participants from Cameroon, Canada, Finland, Ghana, Nigeria, Tanzania and the United States of America with written informed consent and research and ethics approvals as previously described.^119,120^

All bacterial culturing was performed anaerobically, unless otherwise indicated, at 37 °C inside a Coy Vinyl Chamber with a gas mix of 5% H_2_ / 10% CO_2_ / 85% N_2_, operating at 2.5% H_2_. Autoclaved media were sparged for 20 min with N_2_ gas sterilized using a HEPA filter, followed by 24 h equilibration inside the anaerobic chamber before use. Plastic consumables were equilibrated for 24 h inside the anaerobic chamber before use.

Bacterial isolates (**Table S1**) were screened in cultures of 100 µL modified MEGA media, Reinforced Clostridial Media (RCM), Luria Broth (LB) supplemented with 20 mM sodium fumarate, Brain Heart Infusion Broth (BHI), or Peptone Yeast Glucose Broth (PYG) for 72 h at 37 °C in 96-well deep format plates. In all subsequent experiments, *Lactonifactor sp*. BIOML-A5 (NCBI Taxon: 2584658) was cultured in RCM media and *Blautia producta* ATCC 27340 was cultured in PYG media (DSMZ recipe 104). Optical density (OD_600_) was monitored in Hungate tubes with a ThermoScientific Genesys 30 Visible Spectrophotometer.

### Human fecal samples

Glycerol stocks of 0.7% PBS suspensions of human fecal samples were purchased from Finch Therapeutics and OpenBiome. The fecal samples originated from twelve different healthy donors from the United States reported to have a mixture of dietary preferences (i.e. omnivores, vegetarians). Bacterial consortia from these samples were cultured by inoculating 1 mL of modified MEGA media supplemented with 1 mM TML from a glycerol stab for each independent replicate and incubating at 37 °C for 72 h.

### Gnotobiotic mice study

All mouse experiments were conducted in accordance with institutional guidelines and were approved by the University of Washington’s Institutional Animal Care and Use Committee (IACUC) under protocol number 4038-02. Germ-free (GF) Swiss Webster mice (male n = 6, female n = 6) were purchased from the Gnotobiotic Animal Core (GNAC) at the University of Washington. Mice were fed autoclaved standard chow (LabDiet, 5010) and autoclaved water ad libitum. For the colonization study, the GF mice were acclimated in hermetically sealed, positive pressured, and HEPA filtered Tecniplast Isocage P system cages for 4 days before the start of the experiment. Mice were divided into two groups (n = 6/group, 3 males, 3 females); Group 1 was colonized with *B. producta* ATCC 27340 and Group 2 with *B. wexlerae* (GmbC) by oral gavage. Each mouse was gavaged with ∼200 µL cell suspension containing 10^7^ – 10^8^ CFUs. Fecal pellets were sterile collected on day 3 and day 7 and analyzed by 16S rDNA gene sequencing to examine colonization status. Mono-colonization was confirmed for mice colonized with *B. producta* from fecal samples collected on day 3 and day 7; however, *B. wexlerae* was not detected in fecal samples collected on both day 3 and 7, and thus, group 2 was considered vehicle-treated, germ-free mice. On day 7, all mice were provided with autoclaved water containing 1 mM TML for 3 days. On day 10, the mice were euthanized by CO_2_ asphyxiation followed by cardiocentesis to collect blood samples in serum separator tubes. The cecal contents were collected on ice, and liver tissues were collected on dry ice and stored at -80°C until analysis.

## METHOD DETAILS

### Bacterial isolation from human fecal sample

The fecal sample from donor 3 was inoculated in BHI media and cultured for 48 h at 37 °C. Serial dilutions in 1×PBS were plated onto solid BHI agar and incubated at 37 °C for 48 h. Multiple colonies were scraped from the plate and used to inoculate fresh BHI media. Cultures were grown for 48 h in LB media at 37 °C and screened for dVB production by LC-MS/MS. Cultures that produced dVB were serially diluted in 1×PBS, plated onto solid LB agar, and incubated for 48 h at 37 °C. Individual colonies were inoculated into fresh LB media, cultured for 24 h at 37 °C, and screened for dVB production by LC-MS/MS.

### Synthesis of TMC and TMKL

TMC was chemically synthesized as previously described.^121^ TMKL was enzymatically synthesized using a promiscuous aminotransferase, AruH (UniProt ID: Q9HUI9), from *P. aeruginosa* PAO1. (see **Supplementary Note**). Reactions (200 μL) contained 1 μM AruH, 100 mM TML, 400 mM pyruvate, and 50 μM pyridoxal 5’-phosphate (PLP) in 400 mM HEPES buffer (pH 8) and were incubated at room temperature for 2 weeks.

### Preparation of resting cell suspensions and cell lysates for metabolite analysis

A 24-h starter culture of *Lactonifactor sp.* BIOML-A5 or *Blautia producta* was diluted 1:100 into 10 mL of fresh RCM or PYG media, respectively, in 15 mL conical tubes and incubated at 37 °C inside of the anaerobic chamber. When the cultures reached mid-log phase after ∼24 h (OD_600_ ∼ 0.23 for *Lactonifactor* and 0.39 for *B. producta*), TML was added from a 100 mM stock prepared in water to a final concentration of 1 mM and cultures were incubated at 37 °C for 2 h. The tubes were wrapped with parafilm and centrifuged outside of the anaerobic chamber at 3,000 RCF for 7 min at 4 °C. The samples were returned to the anaerobic chamber, and the supernatant was discarded. The cell pellets were resuspended in 10 mL of anaerobic buffer (1× PBS) and centrifuged following the same procedure. This wash step was repeated twice. After discarding the supernatant from the second wash, the cell pellets were resuspended in 1 mL of anaerobic buffer (1× PBS) to yield the final resting cell suspension. To prepare cell lysates, this cell suspension was sonicated for 1 min (2 s on/10 s off) at 20 % amplitude using a QSonica Q500 sonicator with a 1/8-inch microtip inside the anaerobic chamber. To conduct activity assays with cell suspensions or lysates, TML or alternative substrates were added to a final concentration of 1 mM from 100 mM stock solutions prepared in water. Samples were removed at various time points and quenched as described below for metabolite extraction.

### Metabolite extraction from bacterial cultures, resuspensions, and lysates

Samples from cultures, cell suspensions, or lysate were diluted 10-fold in mobile phase B (90% acetonitrile, 10% 10 mM ammonium acetate, 0.26% (v/v) acetic acid) and stored at -20 °C until ready for LC-MS analysis. To prepare for LC-MS analysis, samples were warmed to room temperature, briefly vortexed, and centrifuged at 21,000 RCF for 10 min at room temperature. The supernatant (15 µL) was diluted 10-fold into mobile phase B containing 15 µM of glycine betaine internal standard and transferred to a polypropylene 96-well microplate.

For analysis of dVB-CoA, a procedure for acyl-CoA extraction was adapted as follows.^78^ After a 1-h incubation with TML, cells were centrifuged at 16,000 RCF for 10 min at 4 °C. The supernatant was discarded and the cell pellet was resuspended in 250 µL of a cold solution of 40:20:20 acetonitrile:methanol:water, incubated at -20 °C for 30 min, and centrifuged at 16,000 RCF for 30 min at 4 °C. The supernatant was transferred to a new tube, dried using a vacuum centrifuge, and stored at -20 °C. When ready for LC-MS analysis, samples were resuspended in 150 µL H_2_O and analyzed without dilution.

### Metabolite detection and quantification by LC-MS/MS

All analytes were detected and quantified with LC-MS/MS using a Waters Acquity 2D UPLC liquid chromatography system and a Waters Xevo TQ mass spectrometer.

For analysis of dVB-CoA, samples (5 µL) were injected onto an Agilent Poroshell 120 EC-C18 column (2.1×50 mm, 1.9 µm) at ambient temperature equilibrated with 100% mobile phase A. A gradient method with a flow rate of 0.5 mL/min was applied, varying mobile phase A (30 mM ammonium acetate in water) and mobile phase B (acetonitrile, 0.1% formic acid) as follows: 0-0.5 min (2% B), 0.5-4 min (2% B to 20% B), 4-4.1 min (20% B to 100% B), 4.1-4.4 min (100% B), 4.4-4.5 min (100% B to 2% B), 4.5-5 min (2% B). A full scan using positive mode electrospray ionization was collected from 900-950 *m/z* with a cone voltage of 30 V. The precursor ions of dVB-CoA (909.3 *m/z*) and ^13^C_3_-dVB-CoA (912.3 *m/z*) were fragmented with a collision energy of 30 V and product ions were detected in a full scan of 250-550 *m/z*.

For analysis of all other metabolites (TML, TMKL, dVB, betaine, alanine), samples (5 µL) were injected onto an Agilent Poroshell 120 HILIC-Z column (2.1×50 mm, 2.7 µm) at ambient temperature equilibrated with 100% mobile phase B. A gradient method with a flow rate of 0.5 mL/min was applied, varying mobile phase A (10 mM ammonium acetate in water, 0.26% (v/v) acetic acid) and mobile phase B (90% acetonitrile, 10% 10 mM ammonium acetate, 0.26% (v/v) acetic acid) as follows: 0-2 min (100% B to 83% B), 2-3 min (83% B to 60% B), 3-4 min (60% B to 100% B), 4-4.5 min (100% B). Positive mode electrospray ionization was used with multiple reaction monitoring parameters given in **Table S9.**

### Comparative genomics analysis

The Department of Energy (DOE) Joint Genome Institute (JGI) Integrated Microbial Genomes & Microbiomes (IMG) webtool^122^ was used to identify the *dvb* gene cluster. We first searched the *Lactonifactor sp.* BIOML-A5 genome (taxon/genome ID 2889820897) for thiamine pyrophosphate (TPP)-dependent enzymes using the “Function Search” feature and the pfam identifiers pfam00205, pfam02774, pfam02776, and pfam01855. Hits were filtered based on the presence of neighboring genes encoding a CoA thioesterase/ligase/transferase and a dehydrogenase or aminotransferase. These gene sequences were used as search queries in *Blautia producta* ATCC 27340 (taxon/genome ID 2515154176). Two gene clusters were identified using a cutoff of >70% nucleotide identity for each gene. The top candidate cluster was selected based on the putative annotation of the dehydrogenase gene as an “amino acid dehydrogenase” in both organisms, whereas the dehydrogenase in the other cluster was annotated as a “2-hydroxy acid dehydrogenase”.

### Comparative transcriptomics analysis

Four replicate cultures of *Lactonifactor sp.* BIOML-A5 were inoculated in 15 mL of RCM media in Hungate tubes from 1:100 dilution of a starter culture. Cultures were incubated at 37 °C to mid-log phase (∼24 h, OD_600_ ∼ 0.22) and each of the cultures was split into three 5 mL cultures. The 5 mL cultures were supplemented with either 1 mM TML, 1 mM DL-carnitine, or water, and incubated for 1 h at 37 °C before proceeding to RNA extraction. Cultures were transferred to a 15 mL conical tube, wrapped with parafilm, and centrifuged at 3,000 RCF for 7 min at 4 °C. Cells were resuspended in 800 µL cold TRIzol and incubated on ice for 5 min before transferring to 2 mL FastPrep tubes containing 500 µL of 0.1 mm silica beads. Cells were lysed by bead beating for 90 s at 4,350 RPM with a Benchmark BeadBug 6 homogenizer. Chloroform (400 µL) was added to the cell lysate and incubated for 3 min on ice, followed by centrifugation at 12,000 RCF for 15 min at 4 °C. The aqueous supernatant was transferred to a new tube, and RNA was extracted with the Zymo Direct-zol RNA Miniprep kit (without DNase treatment) according to manufacturer instructions. The RNA was then concentrated with the Zymo RNA Clean and Concentrator kit with DNase treatment. RNA quality was assessed by inspecting the RNA electrophoretogram traces on an Agilent 2100 Bioanalyzer. Sequencing libraries were prepared from extracted RNA using Illumina Stranded Total RNA Prep with Ribo-Zero Plus according to manufacturer instructions. Libraries were sequenced using a NextSeq 500 utilizing a Mid Output Kit v2.5 (300 Cycles) (Illumina). The resulting read depth was an average of 10.5M reads per sample. Quality control was performed with FastQC 0.12.1 followed by adapter trimming with CutAdapt 4.6,^105,106^ using the Illumina Prep and Nextera kit adapter trimming sequences (CTGTCTCTTATACACATCT). Salmon v1.10.1 was used for mapping reads to the *Lactonifactor sp.* BIOML-A5 genome.^107^ A k-mer length of 31 was used for Salmon indexing. DESeq2 1.51.3 was used for differential expression analysis.^108^

### Plasmid cloning, heterologous protein expression, and biochemical assays

Genomic DNA was isolated from *Lactonifactor sp.* BIOML-A5 cultures using the Monarch Genomic DNA Purification kit (New England Biolabs). Genes of interest (*dvbA, dvbBCDE, dvbF*) were amplified by PCR **(Table S10**) and inserted into a linearized pET28a vector by Gibson assembly. Plasmids were verified by Sanger sequencing and transformed via heat shock into chemically competent cells of the *E. coli* BL21(DE3) expression strain.

For heterologous protein expression, glycerol stocks of *E. coli* BL21(DE3) cells transformed with the plasmid of interest were inoculated into 10 mL of LB media with 50 mg/L kanamycin in Hungate tubes covered with aluminum foil and incubated aerobically at 37 °C with shaking at 200 rpm. When cultures reached an OD_600_ of 0.6, isopropyl-b-d-thiogalactopyranoside (IPTG) was added to a final concentration of 250 µM and sodium fumarate dibasic was added to a final concentration of 40 mM. The Hungate tubes were sealed and incubated with shaking at 200 rpm at 15 °C overnight in microaerobic conditions. The cultures were transferred to 15 mL conical tubes under anaerobic conditions, sealed with parafilm, and centrifuged at 3,000 RCF for 5 min at 4 °C. The supernatant was discarded under anaerobic conditions, and the cell pellets were stored at -80 °C until further use.

To test enzyme activity in lysate, cell pellets were resuspended in 1 mL anaerobic phosphate buffered saline (1× PBS) and sonicated for 1 min (2 s on/10 s off) at 20 % amplitude using a QSonica Q500 sonicator with a 1/8-in microtip inside the anaerobic chamber. Reaction mixtures were prepared anaerobically by combining 100 µL of each lysate containing recombinantly expressed DvbA, DvbBCDE, DvbF, or empty vector control, supplementing with 1× PBS where needed to achieve a final volume of 300 µL. To each reaction mixture, TML, methyl viologen, nicotine adenine dinucleotide (oxidized, NAD^+^), and coenzyme A (CoA) were each added to final concentrations of 1 mM. All stock reagents were prepared in water; NAD^+^ and CoA stocks were prepared fresh and kept on ice shortly before use. Reactions were incubated at ambient temperature for 2 h before quenching by dilution in solvent B or processing for acyl-CoA analysis as described above for metabolite extraction and subsequent LC-MS/MS analysis.

### Phylogenetic tree analysis

To assemble a list of homologs for each Dvb enzyme, we used the amino acid sequence of DvbA, DvbC, and DvbF from *Lactonifactor sp.* BIOML-A5 as the query in a BLAST search of the JGI-IMG All Isolate Genomes database^122^ with an e-value cutoff of 1e^-5^. The top 500 hits for each enzyme were filtered to include only proteins from organisms represented in all three searches. A multiple sequence alignment (MSA) was constructed for each protein hit list with MAFFT v7 using the EMBL-EBI Job Dispatcher.^109,123^ Phylogenetic trees were constructed with IQ-TREE 3.0.1, using ModelFinder to determine the best-fit substitution model and assessing branch supports with ultrafast bootstrap approximation (UFBoot2) over 1000 replicates.^110,124,125^ The trees were visualized using the Interactive Tree of Life (iTOL) in the midpoint rooted configuration.^111^

To construct the *Lachnospiraceae* family tree, we used the 272 genomes of human-associated bacteria from the NCBI BioProject accession PRJNA596270.^93^ We supplemented this list with the 12 *Lactonifactor* genomes from the JGI-IMG database, as well as *Blautia* genomes from JGI-IMG (223 strains) that satisfied the following conditions: (1) classified as *Blautia* or *Blautia*_A by GTDB taxonomy,^126^ (2) human-associated, (3) and CheckM2 completeness of at least 99%. After removing duplicates, the final set consisted of 417 unique genomes. The genomes were downloaded from NCBI Datasets (National Center for Biotechnology Information)^127^ and the longest 16S rRNA gene sequence from each genome was extracted with barrnap v.0.9 (average 16S length 1323 +/- 273 bp, median 1435 bp, minimum length 559 bp).^128^ Based on a previous analysis,^93^ the 16S sequence from *Flavonifractor plautii* was included as an outgroup. A phylogenetic tree of the 16S rRNA gene sequences was constructed from a MSA and visualized as described above.

### Metabolite extractions from mouse samples

The blood samples from heart puncture were incubated at room temperature for 60 min, then centrifuged at 5,000 RCF in 1.5 mL microcentrifuge tubes for 2 min. The supernatant was stored at -80 °C prior to metabolite extraction. The serum samples were diluted 10-fold into mobile phase B (90% acetonitrile, 10% 10 mM ammonium acetate, 0.26% (v/v) acetic acid), centrifuged at 4 °C for 10 min at 20,000 RCF. The supernatant was removed and diluted 10-fold into mobile phase B for LC-MS analysis.

The liver samples (30-70 mg) were homogenized in 1× PBS (500 µL/50 mg) and 500 µL zirconium beads for 45 s at 4,350 rpm with a Benchmark BeadBug 6 homogenizer. Homogenized samples were centrifuged at 20,000 RCF for 10 min at 4 °C, diluted 5-fold into mobile phase B, and centrifuged a second time under the same conditions. The supernatant was directly analyzed by LC-MS.

The cecal contents were lyophilized overnight, resuspended in 1× PBS (10 µL/mg dry weight), and vortexed vigorously. Samples were centrifuged at 20,000 RCF for 10 min and the supernatant was removed. The supernatant was mixed in equal parts with a solution of 1:2 MeOH:chloroform and frozen at -80 °C for 15 min. After thawing, the sample was centrifuged at 20,000 RCF for 10 min at room temperature. The top layer was passed through a C-18 Sep-pak column, dried using a SpeedVac, and stored at -20 °C. For LC-MS analysis, samples were resuspended in the same initial volume of 1× PBS and diluted 10-fold into mobile phase B.

### Analysis of human multi-omic data

#### Quantification of bacterial genes and strains in metagenomic data

Protein sequences from “clade 1” of each protein phylogenetic tree were used to generate homolog databases for DvbA, DvbC, and DvbF as described in the results (**Table S11**). A database of false positives was created using the remaining sequences in each phylogenetic tree (**Table S11**). The reference sequence for DavB from *P. putida* was also included in the protein database. A blastx DIAMOND^129^ search with a minimum query coverage of 70%, an e-value of <0.00001, and a percent identity cutoff of >50% was used to align raw metagenomic reads from three publicly available stool metagenomic datasets^21,50,51^ against the compiled protein databases. Reads were counted as positive hits for each protein database if they exceeded the amino acid percent identity cutoffs of 84.8%, 92.6%, and 92.3%, for DvbA, DvbC and DvbF, respectively, and if the amino acid percent identity score was greater than any protein in the false positive database. These thresholds were empirically determined by blastx searching read hits to the JGI IMG All Isolates database to determine the minimum score at which the top hit is a Dvb protein homolog. The positive hits for each database were summed as read counts and converted to RPKM values using the following equation:

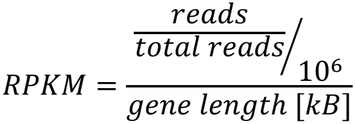

The RPKM values were converted to normalized gene abundance using the following equation:

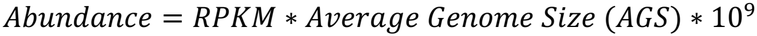

The average genome size of each metagenome was calculated with Microbe Census.^130^

To quantify organism abundance in metagenomic data, bowtie2^112^ was used to align metagenomic reads to bacterial genomes of interest. To account for high similarity between some of the genomes of interest, -k mode was used, allowing up to 19 distinct, valid alignments per read, for each of the 19 genomes quantified. To increase mapping stringency, the minimum score function specification L, -0.4, -0.4 was used. Samtools^113^ was used to calculate the number of reads aligned to each genome and genome length. RPKM of each genome per metagenome was calculated with the following equation:

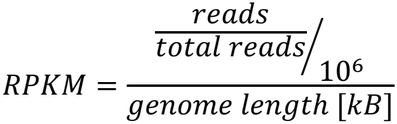

#### Stool metagenomic data processing for random forest model

Stool metagenomic data from the MetaCardis cohort was downloaded from the European Nucleotide Archive (ENA) with accession codes PRJEB37249, PRJEB38742, PRJEB41311 and PRJEB46098. Gut microbial taxonomic abundance was profiled using the standard Gibbons lab pipeline (https://github.com/Gibbons-Lab/pipelines/tree/master/metagenomics). Briefly, the first 5 nucleotides of the raw FASTQ files were filtered and trimmed using FASTP (v 1.1.0) to remove any leftover primer and adapter sequences.^114^ Reads with a mean quality score less than 20 or reads with read length less than 50 nucleotides after trimming were removed from the analysis (metagenomic data preprocessing). Taxonomic assignment was performed using Kraken2 (v 2.1.2) based on the kraken2 pluspf database and species abundance was obtained using Bracken (v 2.6.0).^115^

#### Dietary intake estimation from stool metagenomes

Food-derived DNA and dietary nutrient profiles from human stool metagenomes were quantified using Metagenomic Estimation of Dietary Intake (MEDI).^131^ Taxonomic classification was performed against the MEDI reference database, which links food items from FooDB to NCBI taxonomy identifiers and incorporates genomic assemblies from dietary plants, animals, and fungi alongside human host, bacterial, and archaeal genomes to minimize cross-domain misclassification. Reference sequences were indexed into Kraken2 and Bracken prior to sample quantification. Preprocessed metagenomes were further processed using the Gibbons lab MEDI pipeline (https://github.com/Gibbons-Lab/medi). Reads were taxonomically classified against the MEDI reference database using Kraken2 (v 2.1.3) followed by Bracken (v 2.6.0).^115^

#### Random forest regression analysis of gut microbiota and diet

Serum metabolomic data and associated metadata from the MetaCardis cohort was downloaded from PMID: 35177860.^21^ Processed gut microbial and MEDI reads were imported into R (v 4.5.1) for further analysis. Species-level gut microbial read counts and MEDI-derived food item read counts were centered log ratio (CLR) transformed. Rare gut microbial taxa (i.e., present in less than 30% of samples) and less frequently detected food items (i.e., present in less than 1% of samples or with mean reads less than 10), were removed from further analysis. Samples with paired metagenome and serum metabolome were considered for additional analysis, yielding a total of 733 individuals.

Random forest regression models were trained to predict circulating dVB (*N,N,N*-trimethyl-aminovaleric acid, TMAVA) levels from 625 predictors: clinical covariates (age, sex, BMI, disease status, serum creatinine), serum trimethyllysine (TML, TMAVA precursor), serum pentadecanoate (milk biomarker^52,53^), and Z-scored prevalence filtered CLR abundances of gut microbial species and MEDI-derived food items. Model training, hyperparameter optimization, and out-of-sample evaluation were performed using a repeated cross-validation framework consisting of 5-fold outer cross-validation repeated 3 times. Within each outer training set (80% of samples), hyperparameters were tuned via inner 5-fold cross-validation and a final model was refit on the full outer training set and evaluated on the held-out test set (20% of samples). Packages caret (v 7.0-1)^116^, and ranger (v 0.18.0)^117^ were used. Plots were generated using ggplot2 (v 4.0.1).^132^

#### dVB identification in metabolomic data

dVB was identified as an annotated metabolite (*N,N,N*-trimethyl-aminovaleric acid, TMAVA) in the serum metabolomics MetaCardis dataset. However, dVB was not an annotated metabolite based on standards in the stool metabolomic datasets analyzed (HMP2, Micro-N). To assign an unannotated metabolite as dVB in these datasets, we first searched the list of detected ions from HILIC chromatography and positive mode for the exact mass of dVB (160.133754 ± 0.001). Then, we filtered this list of candidate dVB ions by (1) determining the difference between measured *m/z* and exact mass of annotated metabolites (TML, carnitine, betaine, lysine, and arginine) to predict the expected measured *m/z* of dVB and (2) using the order of retention times of the above molecules to predict the retention time of dVB based on similar in-house chromatography with authentic standards. Based on these criteria, we identified 2-3 possible candidates and assigned dVB as the candidate ion with the highest average peak area, based on the high ionization efficiency of dVB standard observed using similar mass spectrometry conditions.

#### Serum metagenomic and metabolomic correlation analyses

For analysis of the MetaCardis dataset, partial Spearman’s rank correlation and multiple linear regression analyses for serum dVB abundance included age, sex, and pentadecanoate as covariates. Analyses not involving dVB included only age and sex as covariates. For linear regression analyses, dVB abundance and *B. producta* RPKM values were log-transformed and z-scaled, and other continuous variables (i.e., BMI, and fasting plasma triglycerides) were z-scaled. For multiple hypothesis testing correction, *p*-values were adjusted using the Benjamini-Hochberg (BH) method.

## QUANTIFICATION AND STATISTICAL ANALYSIS

All quantitative experiments were performed with at least three biological replicates unless otherwise specified in the figure legends. Statistical analyses were performed using GraphPad Prism v9.4.0 and R v4.5.1.^133^ Details regarding statistical parameters are described in the figure legends.

