## Supplemental Information for "Discovery of a biosynthetic pathway for metabolic disease-associated delta-valerobetaine by anaerobic human gut bacteria"

**Affiliations:**

**Correspondence:** Lauren Rajakovich (ljraj@uw.edu)

### TABLE OF CONTENTS


**Supplemental Note** **Pg. S4-S5**

**Supplemental Methods** **Pg. S6-S8**

- *P. aeruginosa* mutant panel screening
- Heterologous expression and purification of *P. aeruginosa* AruH
- In vitro activity assay for AruH

**Supplemental Figures and Captions** **Pg. S9-S25**

**Figure S1.** Anaerobic metabolism of TML to dVB in complex communities and bacterial isolates.

**Figure S2.** Oxidative Stickland-like TML metabolism in *Lactonifactor sp.* BIOML-A5 and *Blautia producta.*

**Figure S3.** TML induces expression of the *dvb* gene cluster in *Lactonifactor* sp. BIOML-A5.

**Figure S4.** Phylogenetic tree of DvbA protein homologs.

**Figure S5.** Phylogenetic tree of DvbC protein homologs.

**Figure S6.** Phylogenetic tree of DvbF protein homologs.

**Figure S7:** Distribution of the *dvb* gene cluster in the *Lachnospiraceae* family.

**Figure S8.** The *dvb* gene cluster confers the ability to produce dVB.

**Figure S9.** The *dvb* genes are correlated in human stool metagenomes.

**Figure S10.** The correlation between stool dVB and TML levels is dependent on the *dvb* genes.

**Figure S11.** The *dvb* genes are not associated with serum dVB in the MetaCardis cohort.

**Figure S12.** Serum dVB correlates with markers of metabolic syndrome in the MetaCardis cohort.

**Figure S13.** The *dvb* genes and *B. producta* are not correlated with metabolic disease in the MetaCardis cohort.

**Figure S14.** The correlation between *B. producta* and serum dVB is dependent on host factors in the MetaCardis cohort.

**Figure S15.** *P. aeruginosa* AruH produces TMKL from TML.

**Supplemental Table Captions** **Pg. S26**

**Table S1.** Gut bacterial isolates screened for dVB production.

**Table S2.** dvb gene clusters in *Lactonifactor sp.* BIOML-A5 and *Blautia producta*.

**Table S3.** *Lactonifactor sp.* BIOML-A5 differential gene expression analysis.

**Table S4.** Protein homologs for DvbA, DvbC, and DvbF used in phylogenetic tree analysis.

**Table S5.** Bacterial genomes encoding the dvb gene cluster.

**Table S6.** Strains included in the *Lachnospiraceae* phylogenetic tree.

**Table S7.** Spearman correlations of serum dVB with human-associated organisms encoding the *dvb* gene cluster.

**Table S8.** Nonparametric associations between dVB and acylcarnitines.

**Table S9.** MS parameters for metabolite detection.

**Table S10.** Primer sequences for PCR gene amplification.

**Table S11.** Protein databases for metagenomic data analysis.

**Table S12.** *P. aeruginosa* mutant strains screened for dVB production.

**References** **Pg. S27**

### SUPPLEMENTAL NOTE

#### TML metabolism to dVB in *P. aeruginosa* by promiscuous arginine metabolism enzymes

*P. aeruginosa* was previously reported to produce dVB from TML,[1,2] which was attributed to the DavAB pathway characterized in another *Pseudomonas* species (i.e., *P. putida*).[3] Since it was not indicated in the report whether the activity was assessed in anaerobic cultures, we cultured *P. aeruginosa* PAO1 in both aerobic and anaerobic cultures supplemented with TML and observed dVB production in both conditions (**Figures S1B, S15A**). Given that the DavAB pathway requires oxygen, we hypothesized that *P. aeruginosa* may have multiple dVB biosynthesis pathways. First, we searched the *P. aeruginosa* PAO1 genome for homologs of the *P. putida* DavA and DavB proteins. The top hit for DavA had amino acid identity of 39% and an e-value of $1 \times 10^{-47}$ and the top hit for DavB had amino acid identity of 23% and an e-value of 0.002. These distantly related DavAB homologs may have promiscuous activity toward TML and contribute to dVB production by *P. aeruginosa* in aerobic conditions. However, since dVB production was also observed in anaerobic conditions, we considered whether *P. aeruginosa* encodes enzymes that could carry out the oxygen-independent biochemical reactions in proposed Pathways A and B (**Figure 2A**). We used *E. coli* and *Pseudomonas* proteins reported to be involved in lysine and arginine metabolism as BLAST search queries to identify putative decarboxylases or aminotransferases in the *P. aeruginosa* PAO1 genome. We obtained a panel of 28 *P. aeruginosa* mutants strains[4] with disruptions in 28 different annotated decarboxylase or aminotransferase genes and screened them for dVB production in anaerobic cultures supplemented with TML (**Table S12**). After 48 h, we observed dVB accumulation in all strains except mutant strain #26 (**Figure S15B**), which has a transposon insertion in the *aruH* gene (PA4976). AruH has previously been characterized as an arginine-pyruvate transaminase but also demonstrates activity on a broad range of amino acid substrates, including lysine, methionine, leucine, ornithine, and glutamine.[5,6] Based on this reported promiscuity, we hypothesized that AruH might catalyze the conversion of TML to TMKL. To test this hypothesis, AruH was heterologously expressed in *E. coli*, purified, and assessed for activity toward TML. After incubating purified AruH with TML and the co-substrate pyruvate, we observed production of TMKL and the co-product alanine using LC-MS/MS (**Figure S15C**). Controls with heat-treated protein did not show TMKL nor alanine production (**Figure S15C**). Based on this result, we concluded that *P. aeruginosa* does not encode a dedicated set of enzymes for TML metabolism, but rather anaerobic dVB production results from promiscuous activity of amino acid-metabolizing enzymes.

We then used AruH in an enzymatic reaction with a high concentration of TML to synthesize a concentrated stock of TMKL as described in the main text Methods. Substrate conversion was monitored over the course of two weeks, after which >99% TML consumption was observed (**Figures S15D**) We confirmed TMKL synthesis using LC-MS detection of a precursor ion (188.5 *m/z*) with a mass fragmentation pattern consistent with the structure of TMKL (**Figures S15E-F**). This stock solution was used as a chromatography standard and as a substrate for incubations with cell suspensions (**Figures 2, S2**).

### SUPPLEMENTAL METHODS

#### *P. aeruginosa* mutant panel screening

The wild-type *P. aeruginosa* PAO1 strain was cultured in aerobic conditions in 5 mL of Luria-Broth (LB) medium supplemented with 1 mM TML using 10 mL round bottom borosilicate glass culture tubes at 37 °C for 24 h with shaking at 200 rpm. The wild-type *P. aeruginosa* PAO1 and mutant strains were cultured in anaerobic conditions by inoculated in 100 µL of LB media supplemented with 100 mM $NaNO_3$ and 1 mM TML using 96-well deep format plates and incubated in anaerobic conditions at 37 °C for 24 h. The bacteria were cultured inside a Coy Vinyl Chamber with a gas mix of 5% $H_2$ / 10% $CO_2$ / 85% $N_2$, operating at 2.5% $H_2$. Autoclaved media were sparged for 20 min with $N_2$ gas sterilized using a HEPA filter, followed by 24 h equilibration inside the anaerobic chamber before use. Plastic consumables were equilibrated for 24 h inside the anaerobic chamber before use.

#### Heterologous expression and purification of *P. aeruginosa* AruH

Genomic DNA was isolated from *Pseudomonas aeruginosa* PAO1 cultures using the Monarch Genomic DNA Purification kit (New England Biolabs). The *aruH* gene was amplified by PCR using primers listed in **Table S10** and inserted into a linearized pET28a vector **(Table S10)** by Gibson assembly. The plasmid was verified by Sanger sequencing and transformed via heat shock into chemically competent cells of the *E. coli* BL21(DE3) expression strain.

For heterologous protein expression, glycerol stocks of the *E. coli* BL21(DE3) cells transformed with the *aruH* plasmid were inoculated into 1 L of LB media with 50 mg/L kanamycin and incubated aerobically at 37 °C with shaking at 200 rpm. When cultures reached an $OD_{600}$ of 0.6, isopropyl-β-d-thiogalactopyranoside (IPTG) was added to a final concentration of 250 µM. The culture was then incubated aerobically with shaking at 200 rpm at 15 °C overnight. The cell culture was then centrifuged at 6,000 RCF at 4 °C for 20 min. The cell pellet was resuspended in cold lysis buffer (50 mM Tris-HCl pH 7.5, 150 mM NaCl, 10% (v/v) glycerol) to a ratio of 10 mL of buffer per 1 g of cells. A protease inhibitor tablet was dissolved in the suspension, and the cells were lysed with pressurized cell homogenization at 10,000 psi with an Avestin EmulsiFlex-B30. Approximately 200 mg DNase was added to the crude lysate solution prior to centrifugation at 20,000 RCF for 30 min at 4 °C. The supernatant was then loaded onto a gravity flow chromatography column packed with a slurry of $Ni^{2+}$-NTA resin (10 mL of slurry per 100 mL cell lysate). The column was washed with three column volumes lysis buffer followed by three column volumes of wash buffer (50 mM Tris-HCl pH 7.5, 150 mM NaCl, 10% (v/v) glycerol, 50 mM imidazole). The protein was eluted from the resin with 15 mL of elution buffer (50 mM Tris-HCl pH 7.5, 150 mM NaCl, 10% (v/v) glycerol, 250 mM imidazole). Six 2.5 mL fractions were collected and the presence of the AruH protein in each fraction was assessed by SDS-PAGE with Coomassie staining. Fractions containing the AruH protein were combined and concentrated to 2.5 mL by centrifuging at 4,000 RCF at 4 °C in an Amicon Ultra Centrifugal Filter with a 30,000 Da MW cutoff. Th concentrated solution was buffer exchanged into lysis buffer using a PD-10 desalting column. The purified protein solution was flash frozen in aliquots of ~20 µL and stored at -80 °C.

#### AruH in vitro activity assay

A reaction solution (30 µL) containing 1 µM AruH, 1 mM TML, and 1 mM pyruvate in 1× PBS was incubated at room temperature for 24 h. Samples were prepared for and analyzed by LC-MS/MS as described in the Methods section of the main text. The TMKL peak at 188.5 *m/z* was observed in a full scan using positive mode electrospray ionization from 100-200 *m/z* with a cone voltage of 22 V. The 188.5 *m/z* peak was fragmented with a collision energy of 17 V (cone voltage 22 V) and product ions were detected in a full scan from 40 to 200 *m/z*.

### SUPPLEMENTAL FIGURES

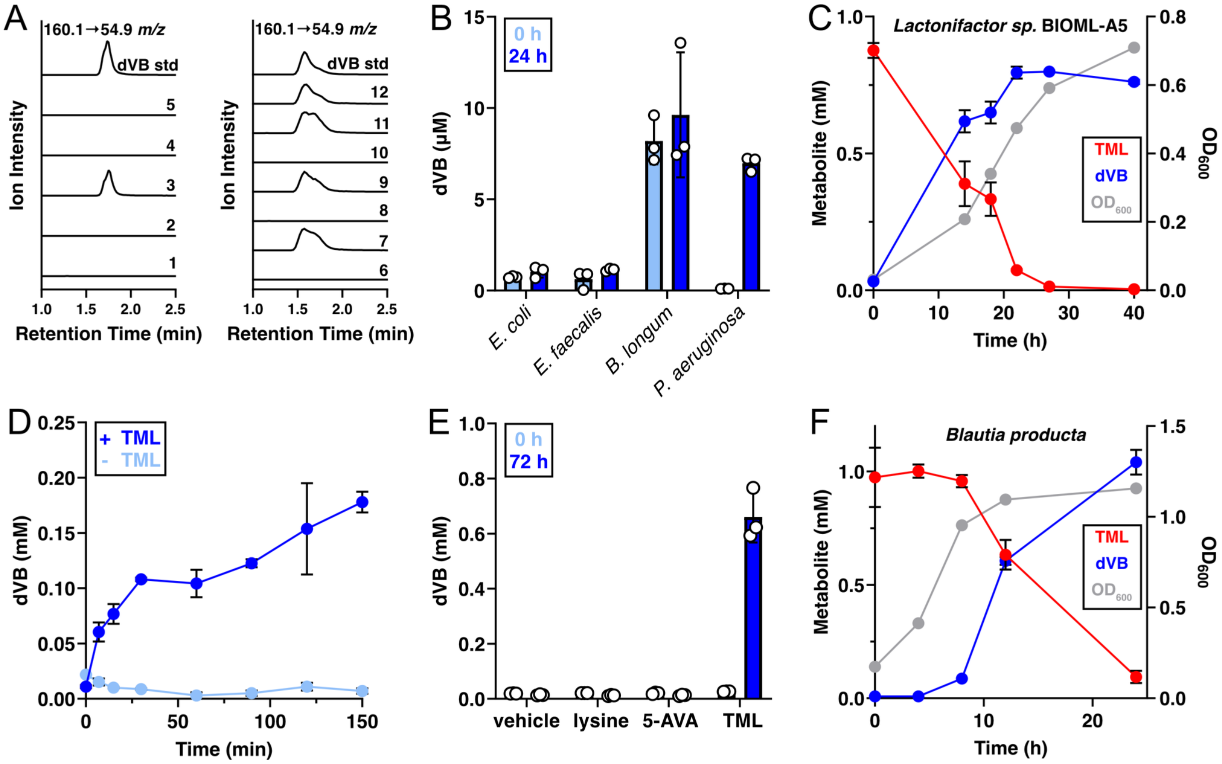


**Figure S1. Anaerobic metabolism of TML to dVB in complex communities and bacterial isolates. (A)** LC-MS/MS chromatograms of dVB (160.1→54.9 *m/z*) from cultures inoculated with 12 human fecal samples after 72 h of anaerobic growth in the presence of 1 mM TML. Samples 1-5 and 6-12 were analyzed using two different LC gradients. Samples 1-5: 0-5 min (92 to 85% B), 5-6 min (85 to 92% B). Samples 6-12: 0-5.5 min (92 to 84.6% B), 5.5-6 min (84.6 to 92% B). **(B)** Concentrations of dVB from anaerobic cultures of *E. coli*, *E. faecalis*, *B. longum*, and *P. aeruginosa* supplemented with 1 mM TML sampled after the initial inoculation (0 h) and after 24 h of growth. **(C)** Concentrations of dVB and TML over time and optical density at 600 nm of anaerobic cultures of *Lactonifactor* sp. BIOML-A5 supplemented with 1 mM TML. **(D)** Time-dependent production of dVB in cell suspensions of *Lactonifactor* sp. BIOML-A5 supplemented with or without 1 mM TML. **(E)** Concentrations of dVB in *Lactonifactor* sp. BIOML-A5 cultures supplemented with water (vehicle), 1 mM lysine, 5-AVA, or TML after the initial inoculation (0 h) and after 72 h of anaerobic growth. **(F)** Concentrations of dVB and TML over time and optical density at 600 nm of anaerobic cultures of *Blautia producta* supplemented with 1 mM TML.

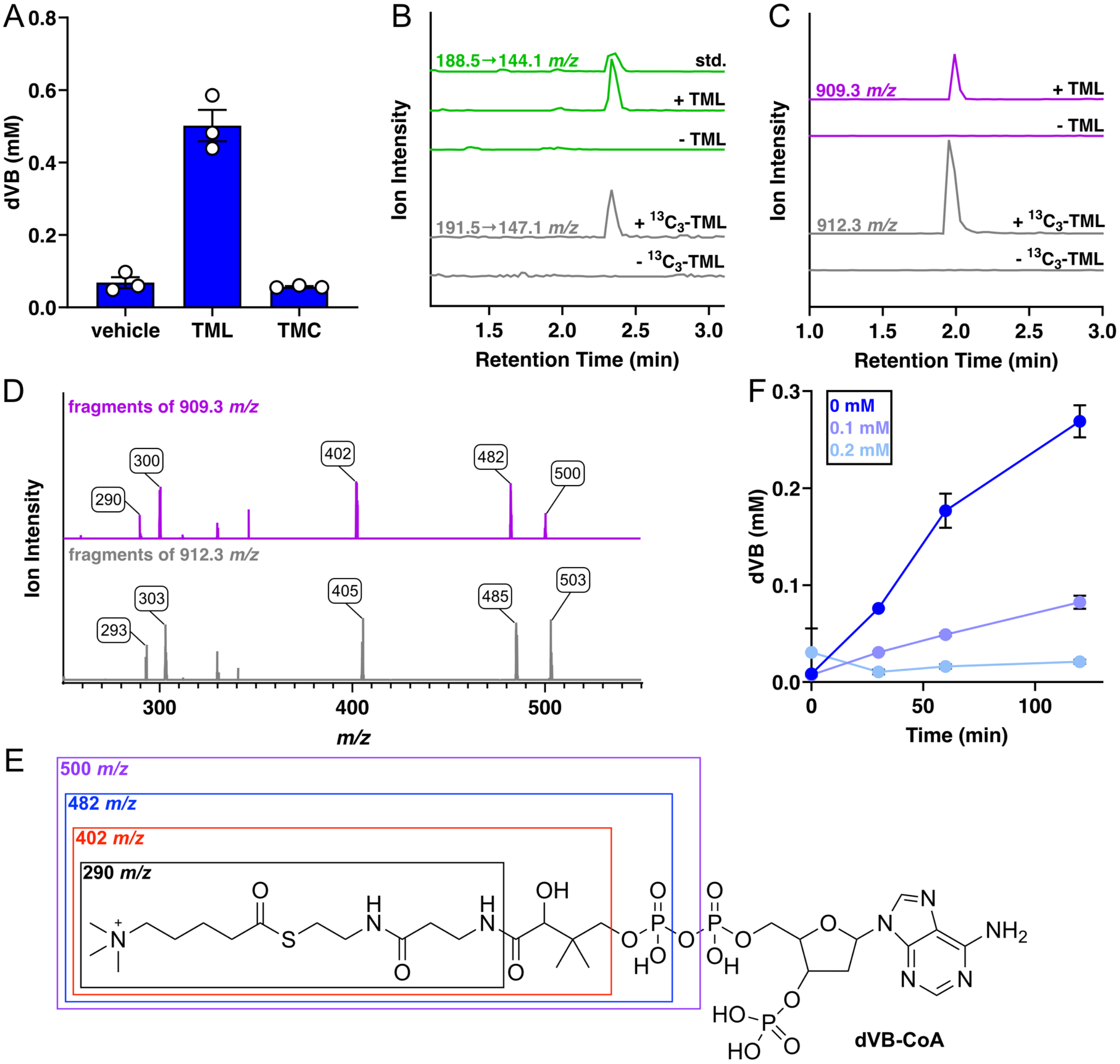


**Figure S2. Oxidative Stickland-like TML metabolism in *Lactonifactor sp.* BIOML-A5 and *Blautia producta.* (A)** Concentrations of dVB in lysates of *Lactonifactor sp.* BIOML-A5 incubated with 1 mM TML, TMC, or water (vehicle) for 2 h. **(B)** LC-MS/MS chromatograms of TMKL (188.5→144.1 *m/z*) and $^{13}C_3$-TMKL (191.5→147.1 *m/z)*, from resting cell suspensions of *B. producta* incubated with 1 mM TML, $^{13}C_3$-TML, or water (vehicle) for 2 h. **(C)** Extracted ion chromatograms for dVB-CoA (909.3 *m/z*) and $^{13}C_3$-dVB-CoA (912.3 *m/z*) in resting cell suspensions of *B. producta* incubated with 1 mM TML, $^{13}C_3$-TML, or water (vehicle) for 1 h. **(D)** Mass spectra of product ions from fragmentation of the dVB-CoA precursor ion in samples from *B. producta*. **(E)** Chemical structure of dVB-CoA and predicted fragment structures corresponding to the product ions detected by LC-MS/MS. **(F)** Concentration of dVB in resting cell suspensions of *B. producta* when incubated with varying concentrations of NTZ. Chromatograms shown are representative of three independent replicates.

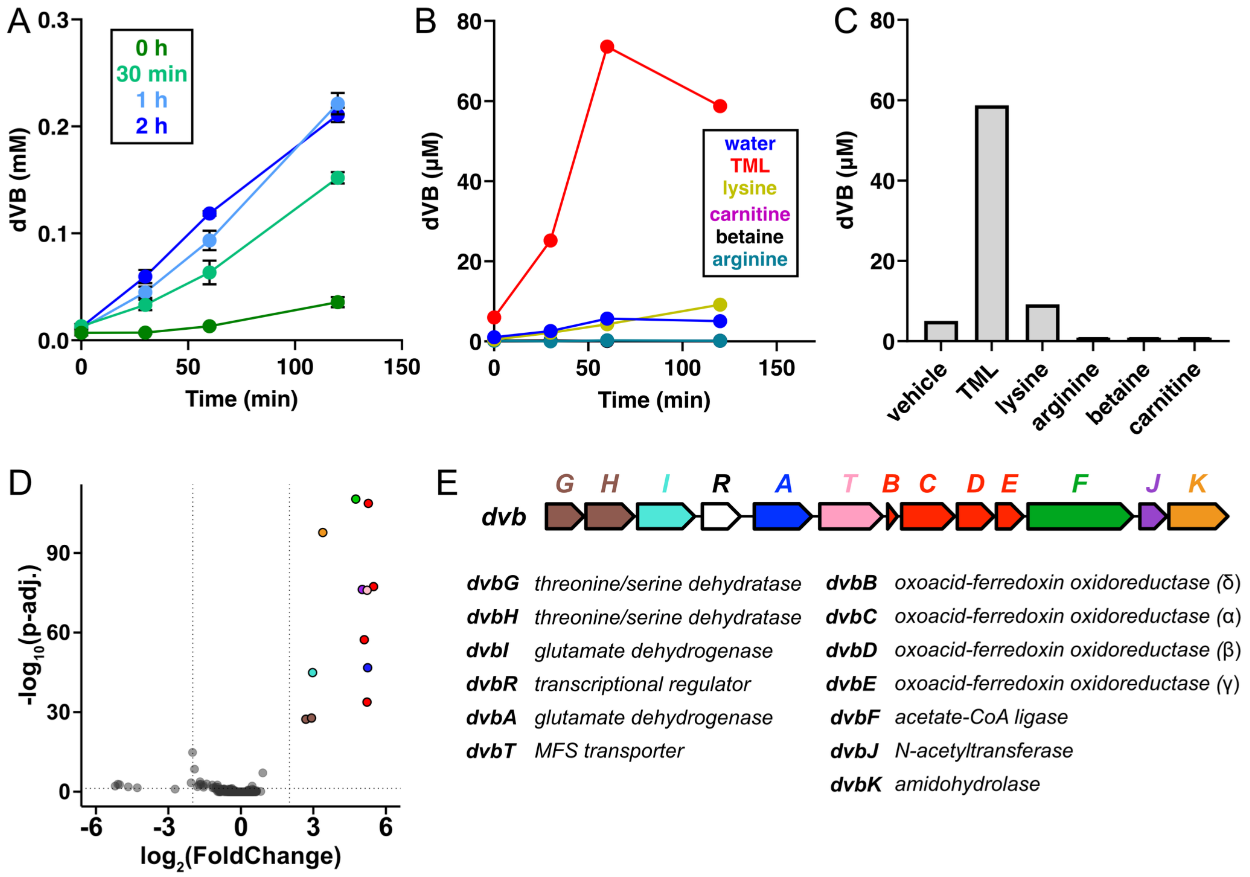


**Figure S3. TML induces expression of the *dvb* gene cluster in *Lactonifactor sp.* BIOML-A5.** **(A)** Concentrations of dVB produced from TML in resting cell suspensions of *Lactonifactor sp.* BIOML-A5 that had been previous cultured in the presence of 1 mM TML for various lengths of time during mid-log phase. **(B)** Concentrations of dVB produced from TML in resting cell suspensions of *Lactonifactor sp.* BIOML-A5 that had been previously induced with 1 mM TML or structural analogs for 2 h during mid-log phase. **(C)** Final concentrations of dVB at 2 h from the experiment shown in panel B. **(D)** Differential gene expression analysis of *Lactonifactor sp.* BIOML-A5 cell cultures supplemented with TML compared to carnitine control. The color of each significantly upregulated gene is linked to genes in panel D. Dotted lines indicate $p_{adj} = 0.05$ and $|\log_2(FC)| = 2$ cutoffs. **(E)** Cartoon depiction and JGI-IMG functional annotations for the full set of genes in *Lactonifactor sp.* BIOML-A5 upregulated by TML.

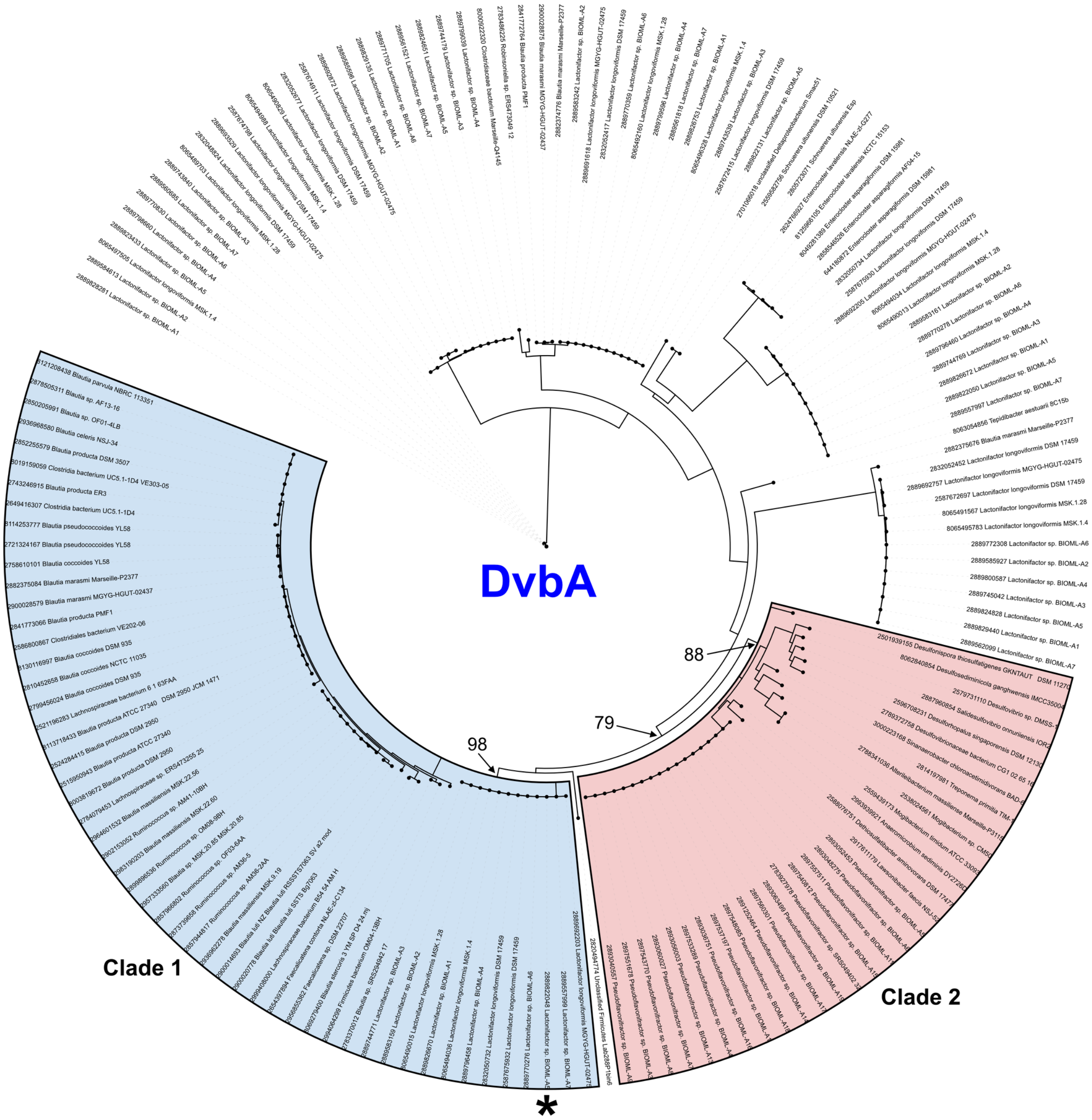


**Figure S4. Phylogenetic tree of DvbA protein homologs.** Clade 1 contains the *Lactonifactor sp.* BIOML-A5 DvbA protein, marked with an asterisk, and includes all functional homologs. Clade 2 is the nearest neighbor clade that are not functional homologs. Branch supports are indicated for selected nodes separating clades 1 and 2. Leaves are labeled with IMG/MER gene ID of the protein homolog and strain name.

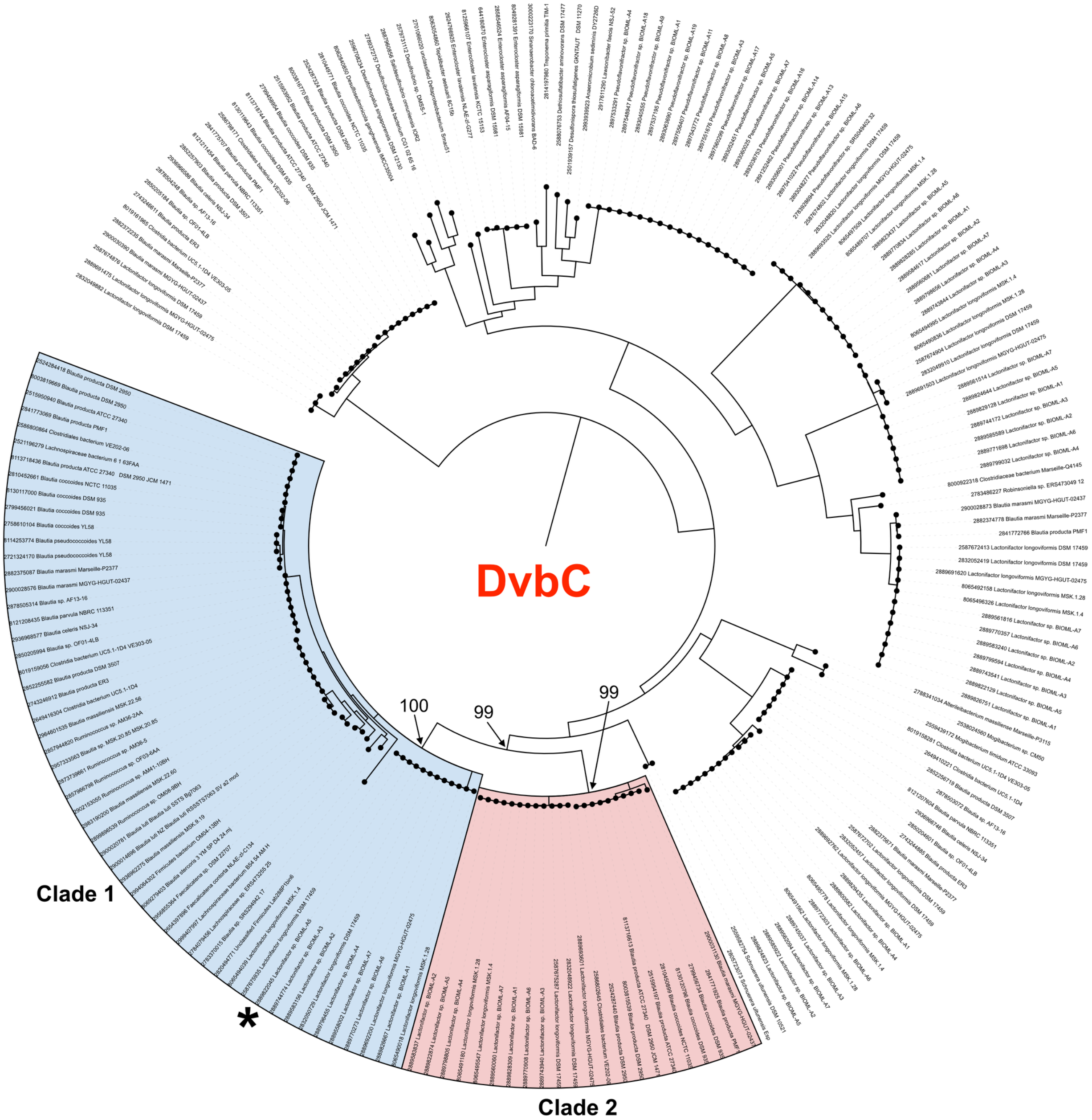


**Figure S5. Phylogenetic tree of DvbC protein homologs.** Clade 1 contains the *Lactonifactor sp.* BIOML-A5 DvbC protein, marked with an asterisk, and includes all functional homologs. Clade 2 is the nearest neighbor clade that are not functional homologs. Branch supports are indicated for selected nodes separating clades 1 and 2. Leaves are labeled with IMG/MER gene ID of the protein homolog and strain name.

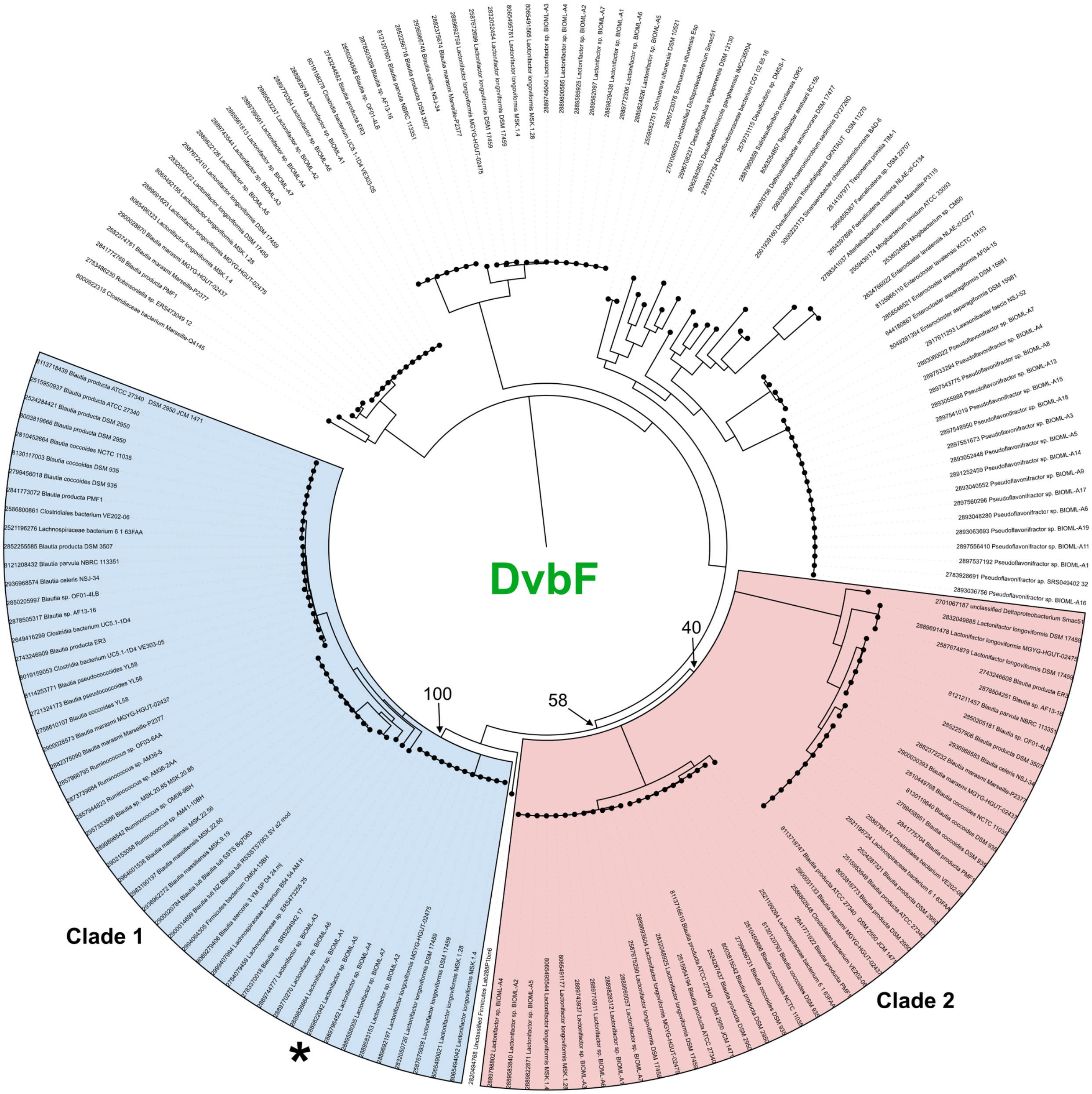


**Figure S6. Phylogenetic tree of DvbF protein homologs.** Clade 1 contains the *Lactonifactor sp.* BIOML-A5 DvbF protein, marked with an asterisk, and includes all functional homologs. Clade 2 is the nearest neighbor clade that are not functional homologs. Branch supports are indicated for selected nodes separating clades 1 and 2. Leaves are labeled with IMG/MER gene ID of the protein homolog and strain name.

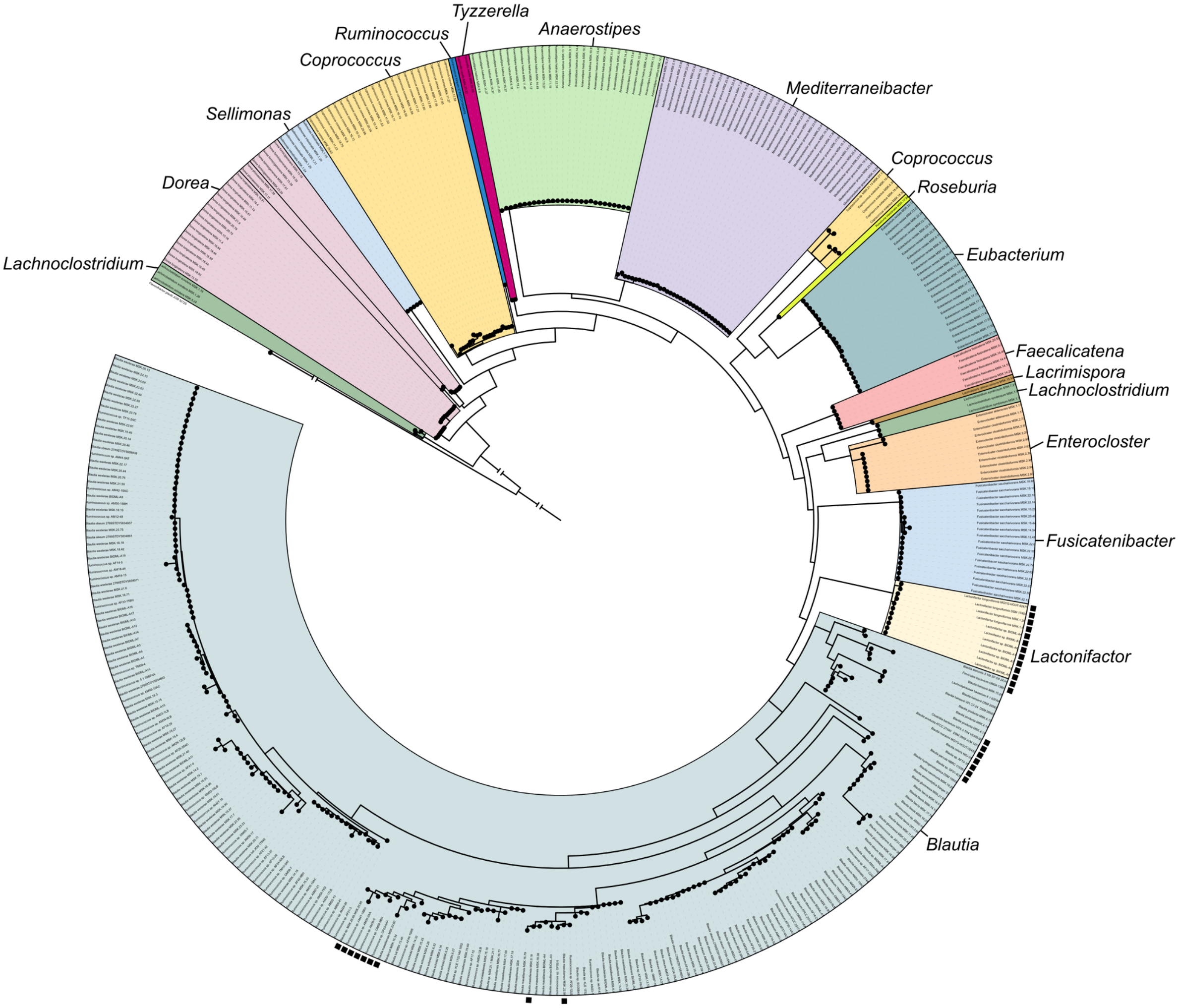


**Figure S7: Distribution of the *dvb* gene cluster in the *Lachnospiraceae* family.** The phylogenetic tree was constructed based on the 16S rRNA gene sequences for all human-associated *Lachnospiraceae* bacteria (**Table S6**). Strain names are based on IMG taxonomy and colors are based on IMG genus name (**Table S6**). Strains encoding the *dvb* gene cluster are denoted with a black square.

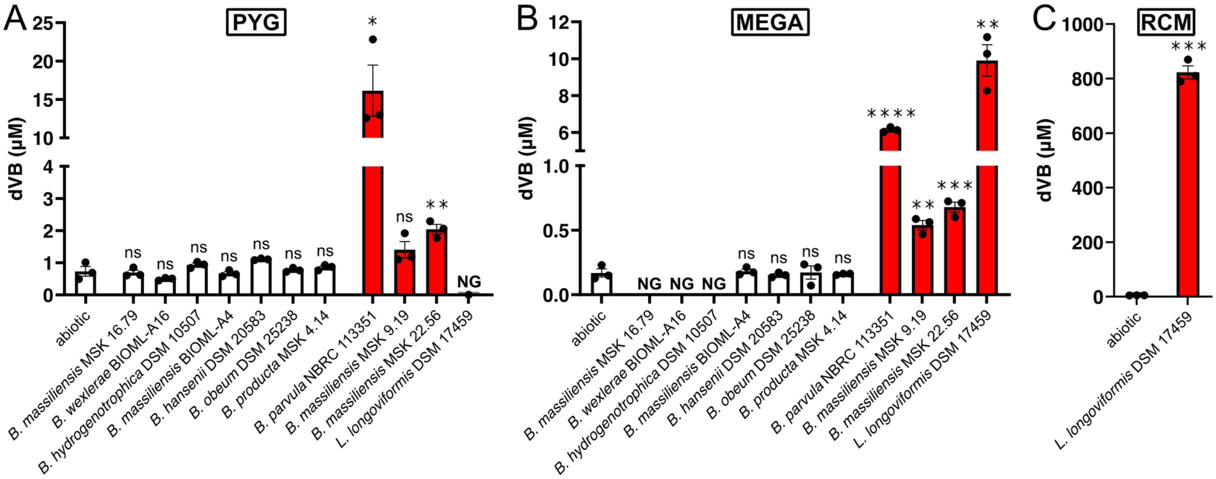


**Figure S8. The *dvb* gene cluster confers the ability to produce dVB.** Concentrations of dVB in cultures of *Blautia* and *Lactonifactor* strains after anaerobic growth for 72 h in **(A)** PYG, **(B)** MEGA and **(C)** RCM media supplemented with 1 mM TML. Filled red bars indicate strains that encode the *dvb* gene cluster and filled white bars indicate strains that do not encode the *dvb* gene cluster. NG indicates no bacterial growth in the specific media condition. Statistical analysis was performed using unpaired Welch’s t-test (*, $p < 0.05$; **, $p < 0.01$; ***, $p < 0.001$; ****, $p < 0.0001$).

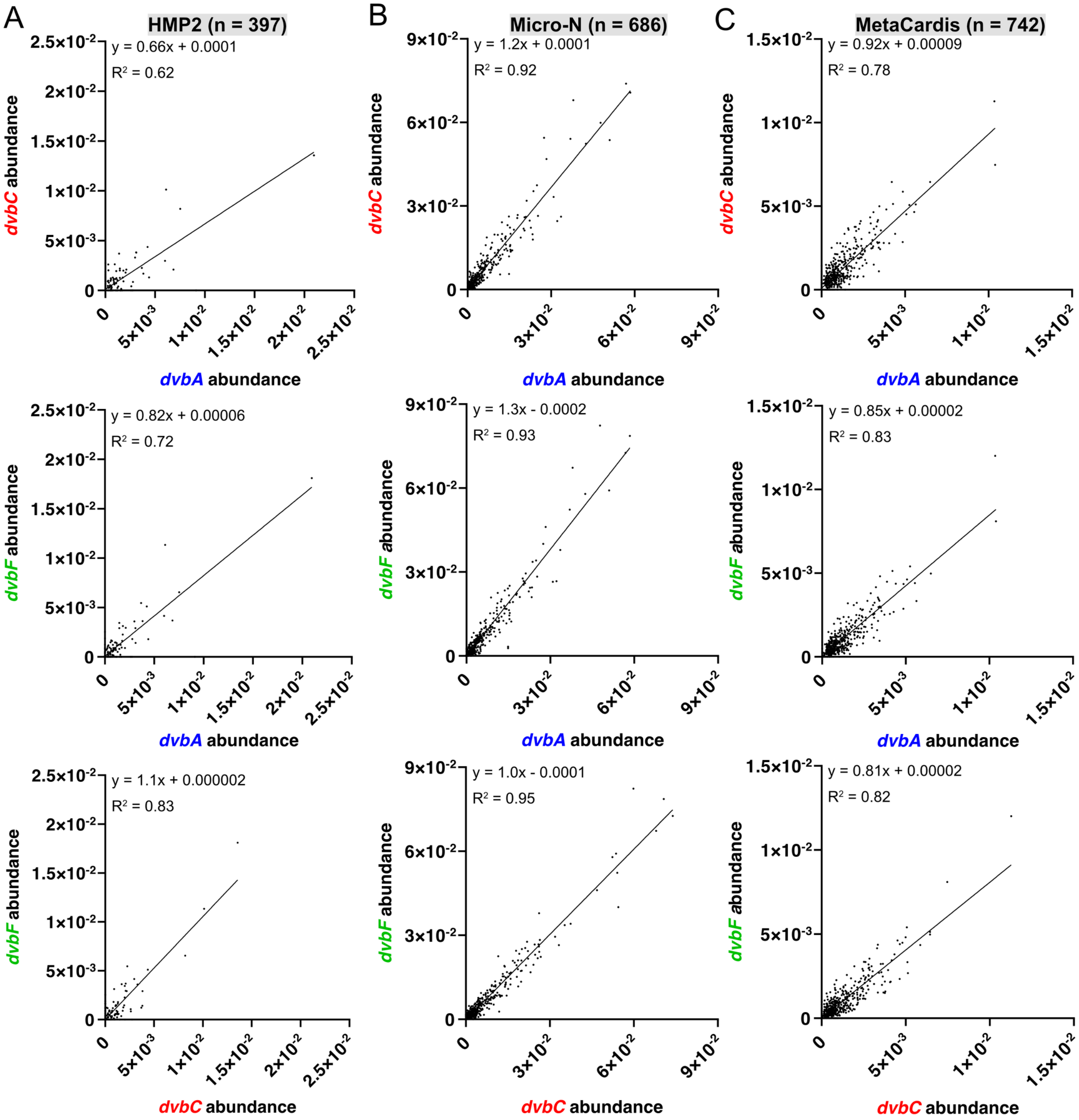


**Figure S9. The *dvb* genes are correlated in human stool metagenomes.** Correlations between the abundance of three *dvb* genes in stool metagenomes from (A) HMP2, (B) Micro-N, and (C) MetaCardis cohorts with a linear regression model.

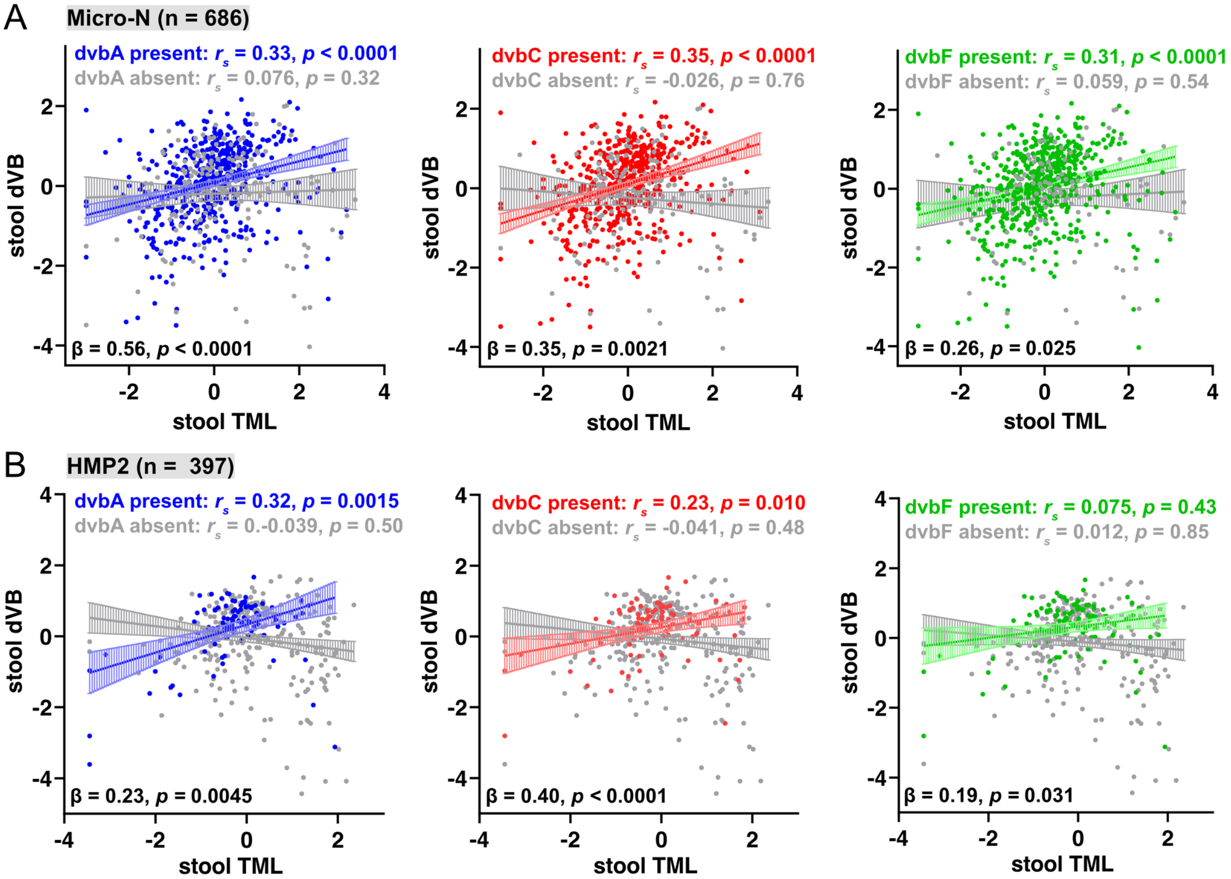


**Figure S10. The correlation between stool dVB and TML levels is dependent on the *dvb* genes.** Correlation of stool dVB and stool TML metabolites in samples with and without *dvb* genes from the **(A)** Micro-N and **(B)** HMP2 cohorts. Metabolite abundances were log-transformed and z-scaled. The linear fit is shown as a solid line, and the error bars represent 95% CI. The β-coefficients and *p*-values for the interaction terms between TML and *dvb* genes from linear regression models are reported, as well as Spearman’s rank correlation coefficients ($r_s$) and associated *p*-values for each group.

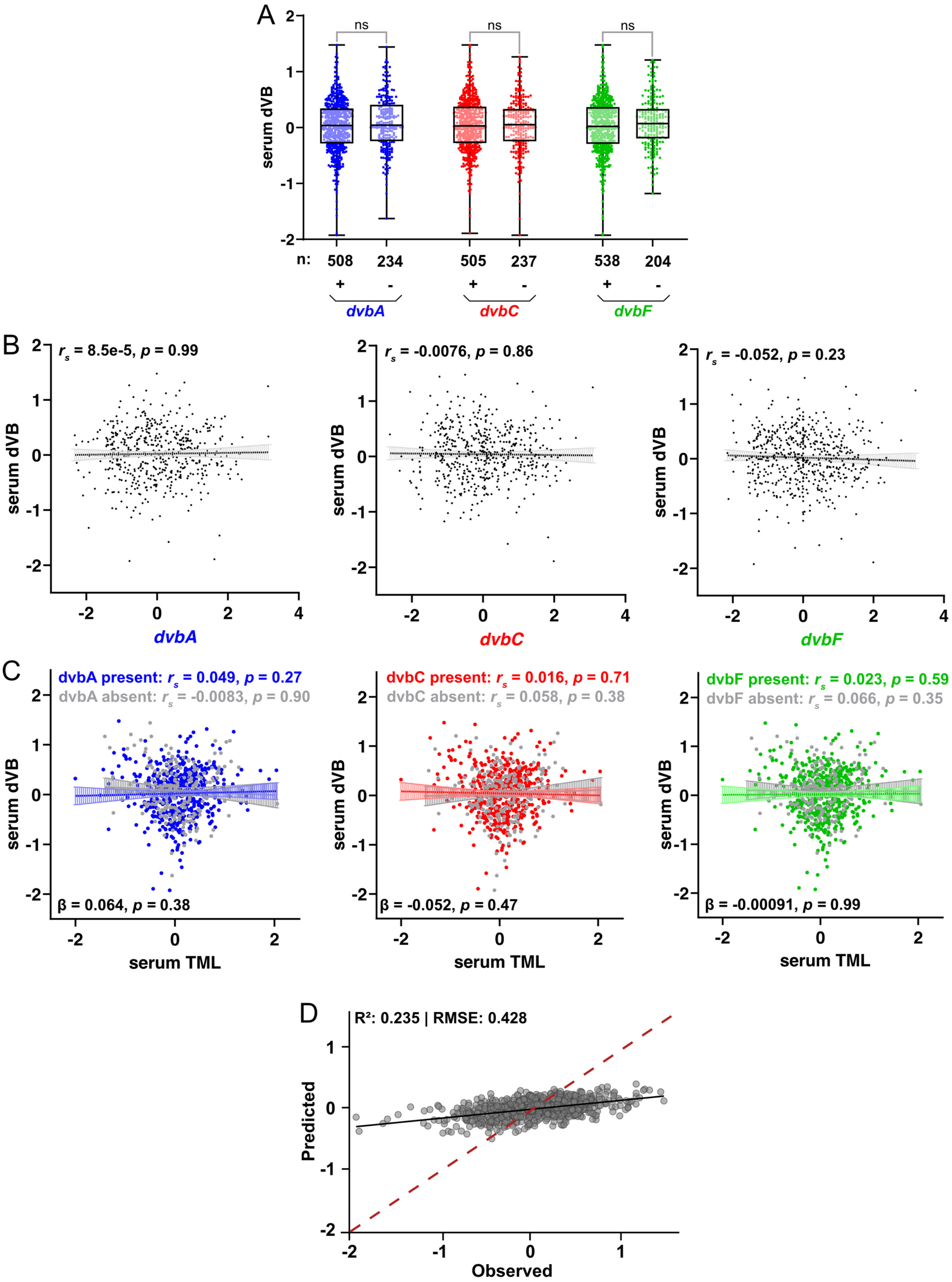

A
serum dVB
2
1
0
-1
-2
ns
ns
ns
n: 508 234 505 237 538 204
+ - + - + -
dvbA
dvbC
dvbF
B
$r_s$ = 8.5e-5, $p$ = 0.99
serum dVB
2
1
0
-1
-2
-2 0 2 4
dvbA
$r_s$ = -0.0076, $p$ = 0.86
serum dVB
2
1
0
-1
-2
-2 0 2 4
dvbC
$r_s$ = -0.052, $p$ = 0.23
serum dVB
2
1
0
-1
-2
-2 0 2 4
dvbF
C
dvbA present: $r_s$ = 0.049, $p$ = 0.27
dvbA absent: $r_s$ = -0.0083, $p$ = 0.90
serum dVB
2
1
0
-1
-2
β = 0.064, $p$ = 0.38
-2 0 2
serum TML
dvbC present: $r_s$ = 0.016, $p$ = 0.71
dvbC absent: $r_s$ = 0.058, $p$ = 0.38
serum dVB
2
1
0
-1
-2
β = -0.052, $p$ = 0.47
-2 0 2
serum TML
dvbF present: $r_s$ = 0.023, $p$ = 0.59
dvbF absent: $r_s$ = 0.066, $p$ = 0.35
serum dVB
2
1
0
-1
-2
β = -0.00091, $p$ = 0.99
-2 0 2
serum TML
D
$R^2$: 0.235 | RMSE: 0.428
Predicted
1
0
-1
-2
-2 -1 0 1
Observed

**Figure S11. The *dvb* genes are not associated with serum dVB in the MetaCardis cohort.** **(A)** Serum dVB levels in samples with or without *dvb* genes. Statistical analysis was performed using the Mann-Whitney U test (ns, $p > 0.05$). **(B)** Linear correlation analysis of serum dVB and *dvb* gene abundance, excluding samples with zero gene abundance. Statistical analysis was performed using Spearman’s rank correlation. **(C)** Correlation of serum dVB and serum TML in samples with and without *dvb* genes. The linear fit is shown as a solid line, and the error bars represent 95% CI. The $\beta$-coefficients and $p$-values for the interaction terms between TML and *dvb* genes from linear regression models are reported, as well as Spearman’s rank correlation coefficients ($r_s$) and associated $p$-values for each group. Metabolite and gene abundances were log-transformed and z-scaled. **(D)** Comparison of observed and random forest-predicted serum dVB across all held-out observations. Points represent individual mean out-of-fold prediction of 5-fold cross-validation (15 outer folds total, n=733). The dashed diagonal indicates exact agreement, and the solid black line shows the ordinary least squares fit. Out-of-fold predictive performance across the 15 outer folds was $R^2 = 0.235$ and RMSE = 0.428.

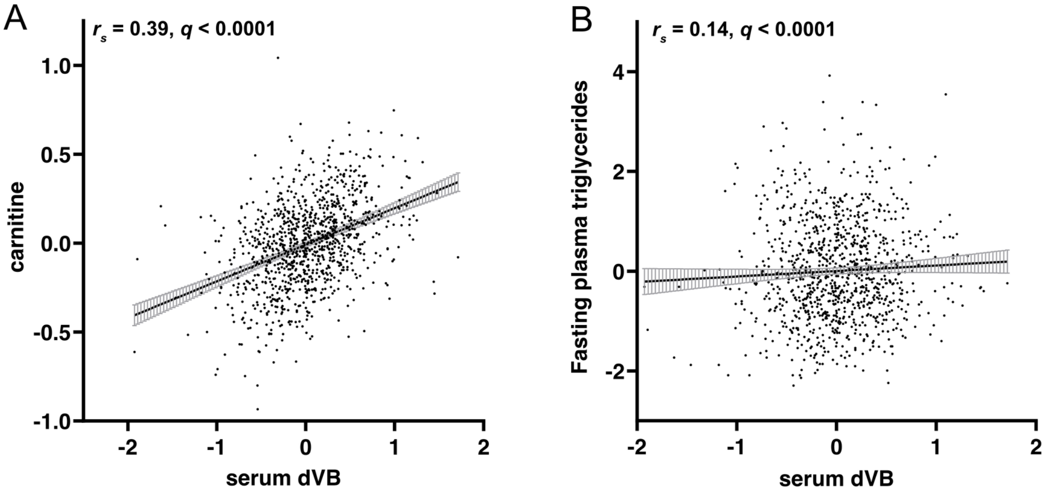


**Figure S12. Serum dVB correlates with markers of metabolic syndrome in the MetaCardis cohort.** Correlation of serum dVB levels with **(A)** carnitine and **(B)** fasting plasma triglycerides. Metabolite abundances were log transformed and z-scaled. The linear fit is shown as a solid line, and the error bars represent 95% CI. Statistical analysis was performed using Spearman’s rank correlation.

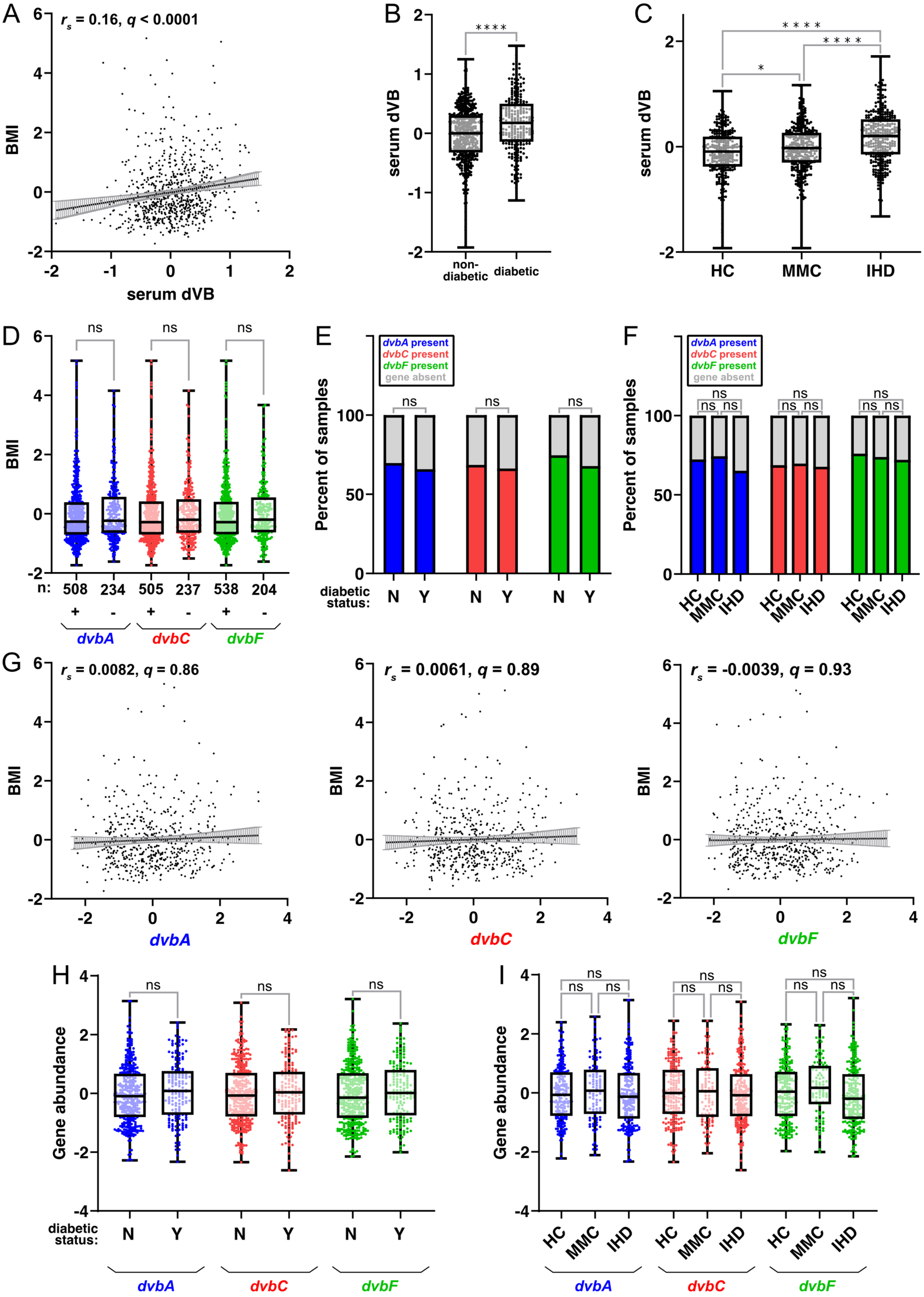

A
$r_s$ = 0.16, $q$ < 0.0001
BMI
6
4
2
0
-2
-2 -1 0 1 2
serum dVB
B
****
serum dVB
2
1
0
-1
-2
non-diabetic
diabetic
C
****
****
*
serum dVB
2
0
-2
HC MMC IHD
D
ns ns ns
BMI
6
4
2
0
-2
n: 508 234 505 237 538 204
+ - + - + -
*dvbA* *dvbC* *dvbF*
E
*dvbA* present
*dvbC* present
*dvbF* present
gene absent
ns ns ns
Percent of samples
100
50
0
diabetic status: N Y N Y N Y
F
*dvbA* present
*dvbC* present
*dvbF* present
gene absent
ns ns ns
ns ns ns
ns ns ns
Percent of samples
100
50
0
HC MMC IHD HC MMC IHD HC MMC IHD
G
$r_s$ = 0.0082, $q$ = 0.86
BMI
6
4
2
0
-2
-2 0 2 4
*dvbA*
$r_s$ = 0.0061, $q$ = 0.89
BMI
6
4
2
0
-2
-2 0 2 4
*dvbC*
$r_s$ = -0.0039, $q$ = 0.93
BMI
6
4
2
0
-2
-2 0 2 4
*dvbF*
H
ns ns ns
Gene abundance
4
2
0
-2
-4
diabetic status: N Y N Y N Y
*dvbA* *dvbC* *dvbF*
I
ns ns ns
ns ns ns
ns ns ns
Gene abundance
4
2
0
-2
-4
HC MMC IHD HC MMC IHD HC MMC IHD
*dvbA* *dvbC* *dvbF*

**Figure S13. The *dvb* genes and *B. producta* are not correlated with metabolic disease in the MetaCardis cohort.** **(A)** Correlation of BMI and serum dVB with a linear regression model. The linear fit is shown as a solid line, and the error bars represent 95% CI. Statistical analysis was performed using Spearman’s rank correlation. **(B)** Serum dVB levels in diabetic and non-diabetic individuals. **(C)** Serum dVB levels in healthy controls (HC) compared to individuals with metabolic disease (MMC) and ischemic heart disease (IHD). **(D)** BMI for individuals with *dvb* genes present or absent in stool metagenomes. **(E)** Prevalence of *dvb* genes in diabetic (Y) and non-diabetic (N) individuals. **(F)** Prevalence of *dvb* genes in healthy controls (HC) compared to individuals with metabolic disease (MMC) and ischemic heart disease (IHD). **(G)** Linear regression (solid line) of BMI and each *dvb* gene abundance. The linear fit is shown as a solid line, and the error bars represent 95% CI. Statistical analysis was performed using Spearman’s rank correlation. **(H)** Abundance of *dvb* genes in diabetic (Y) and non-diabetic individuals (N). **(I)** Abundance of *dvb* genes in healthy controls (HC) compared to individuals with metabolic disease (MMC) and ischemic heart disease (IHD). Asterisks indicate statistical significance (*, $p < 0.05$; **, $p < 0.01$; ***, $p < 0.001$; ****, $p < 0.0001$) determined by Mann-Whitney U test (panels B-D, H, I) or chi-square test (panels E-F). Metabolite, gene, and organism abundances were log-transformed and z-scaled; BMI values were z-scaled.

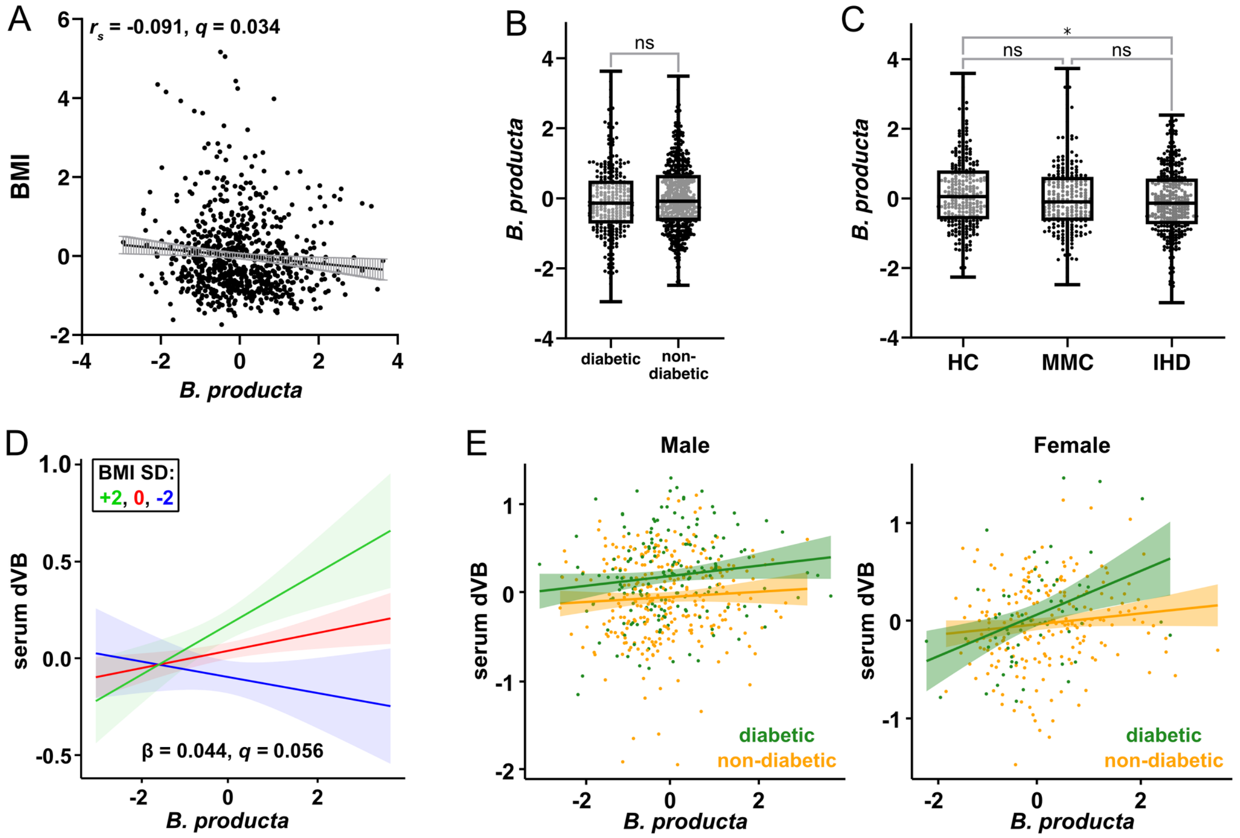


**Figure S14. The correlation between *B. producta* and serum dVB is dependent on host factors in the MetaCardis cohort. (A)** Linear regression (solid line, 95% CI) of BMI and *B. producta* abundance. Statistical analysis was performed using Spearman’s rank correlation. **(B)** *B. producta* abundance in diabetic and non-diabetic individuals. **(C)** *B. producta* abundance in healthy controls (HC) compared to individuals with metabolic disease (MMC) and ischemic heart disease (IHD). **(D)** Linear regressions for serum dVB and *B. producta* at the average BMI (red) and 2 standard deviations (SD) above (green) and below (blue) the average. The β-coefficient and *q*-values for the interaction term between *B. producta* and BMI is reported. **(E)** Linear regression (solid lines, 95% CI) of serum dVB and *B. producta* for males and females separated by diabetic status. Asterisks indicate statistical significance (*, $p < 0.05$; **, $p < 0.01$; ***, $p < 0.001$; ****, $p < 0.0001$) determined by Mann-Whitney U test (panels B-C). Metabolite and organism abundances were log-transformed and z-scaled; BMI values were z-scaled.

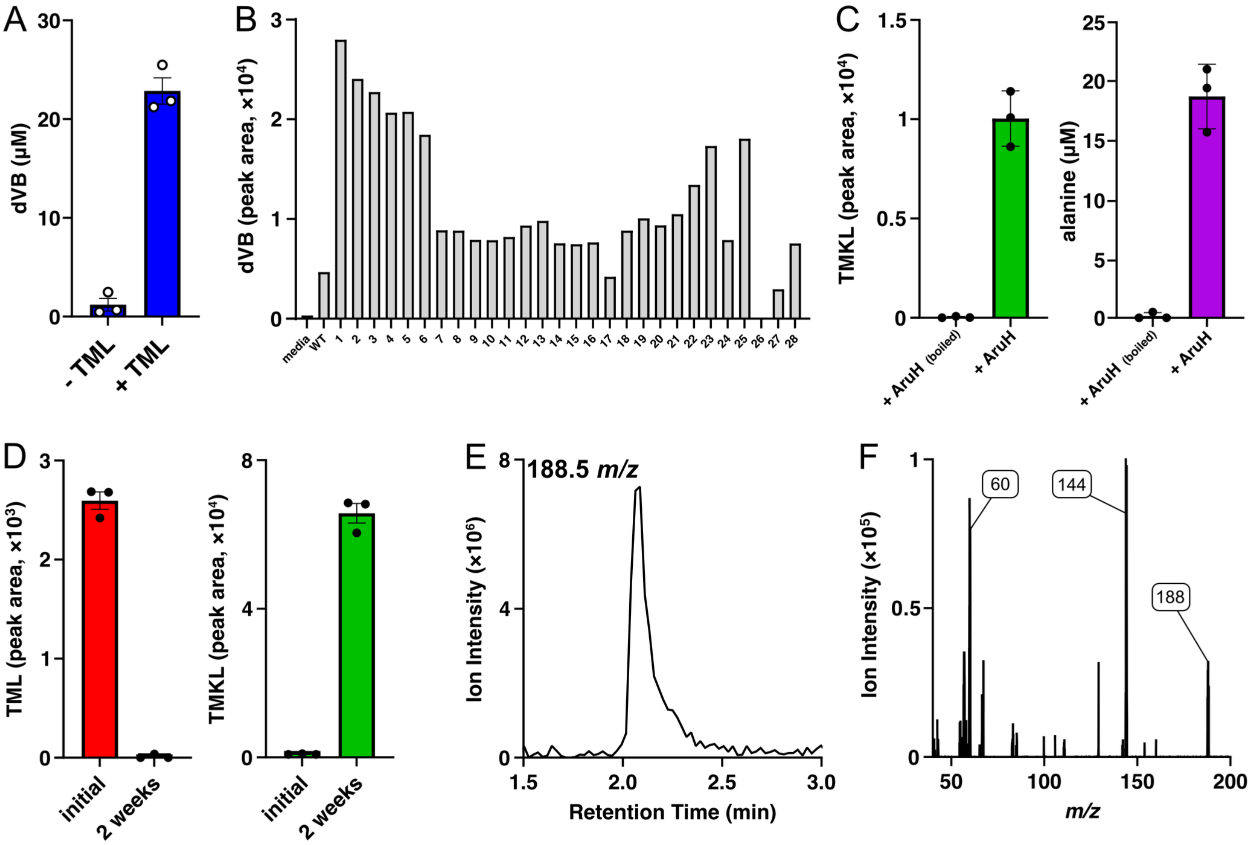



**Figure S15. *P. aeruginosa* AruH produces TMKL from TML. (A)** dVB concentration at 24 h in aerobic *P. aeruginosa* PAO1 cultures supplemented with and without 1 mM TML. **(B)** dVB peak areas (160.1→100.9 *m/z*) from anaerobic cultures of *P. aeruginosa* mutant strains after 24 h. **(C)** TMKL peak areas (and alanine concentrations in *in vitro* reaction mixtures with and without functional AruH at 2 h. **(D)** TML peak areas (189.05→129.95 *m/z*) and TMKL peak areas (188.5→60 *m/z*) in an *in vitro* reaction with a high concentration of TML at the initial timepoint and after 2 weeks. **(E)** Extracted ion chromatogram (188.5 *m/z*) from an *in vitro* reaction containing TML, pyruvate, and AruH. **(F)** Mass spectrum of product ions from fragmentation of the 188.5 *m/z* precursor ion detected in the reaction mixture in panel C.

### SUPPLEMENTAL TABLE CAPTIONS

**Table S1. Gut bacterial isolates screened for dVB production.** List of strains (n=97), culture media used for screening, and strain sources.

**Table S2. dvb gene clusters in *Lactonifactor sp.* BIOML-A5 and *Blautia producta*.** Gene name, IMG gene ID, IMG gene annotation, and percent amino acid identity and similarity between *Lactonifactor sp.* BIOML-A5 and *Blautia producta*.

**Table S3. *Lactonifactor sp.* BIOML-A5 differential gene expression analysis.** Quantification of transcripts detected (TPM) and comparison of transcript abundance in the presence of TML compared to water and carnitine controls.

**Table S4. Protein homologs for DvbA, DvbC, and DvbF used in phylogenetic tree analysis.** List of proteins from BLAST searches of the DvbA, DvbC, and DvbF protein sequences from *Lactonifactor sp.* BIOML-A5 in the JGI-IMG database. Proteins in clades 1 and 2 annotated in Figures S4-6 are indicated.

**Table S5. Bacterial genomes encoding the dvb gene cluster.** List of strains encoding functional homologs of DvbA, DvbC, and DvbF and their host-association.

**Table S6. Strains included in the *Lachnospiraceae* phylogenetic tree.** List of strains with IMG organism name, GTDB species classification, IMG genome ID, NCBI assembly accession number, and length of 16S gene. Strains encoding the dvb gene cluster and tested for dVB production in vivo are indicated.

**Table S7. Spearman correlations of serum dVB with human-associated organisms encoding the *dvb* gene cluster.** Bacterial genomes mapped and quantified using bowtie2 and statistical correlations with serum dVB in the MetaCardis cohort.

**Table S8. Nonparametric associations between dVB and acylcarnitines.** Spearman's rho, *p*-value and FDR-corrected *p*-value (*q*-value) for the correlation between serum dVB and each of the 59 serum acylcarnitines detected in the MetaCardis cohort.

**Table S9. MS parameters for metabolite detection.** Multiple reaction monitoring (MRM) parameters for dVB, TML, TMKL, alanine, and glycine betaine.

**Table S10. Primer sequences for PCR gene amplification.** Forward and reverse primer sequences for *dvbA*, *dvbBCDE*, and *dvbF* genes from *Lactonifactor sp.* BIOML-A5 and the *aruH* gene from P. aeruginosa PAO1.

**Table S11. Protein databases for metagenomic data analysis.** Lists of DvbA, DvbC and DvbF protein homologs and false positive protein database for gene searches using DIAMOND.

**Table S12. *P. aeruginosa* mutant strains screened for dVB production.** List of *P. aeruginosa* PAO1 strains, Tn-insertion location, mutated ORF, UniProt ID, and protein annotation.
